# MFSD8 is a cognate lysosomal LPG importer sustaining BMP biosynthesis

**DOI:** 10.64898/2026.12.08.772216

**Authors:** Sarita Rani Patnaik, Alperen Serdaroglu, Francisco J. Acuña Vázquez, Salim Sioud, Claudia Palacios-Sanchez, Musa H. Sannan, Syed A. Waahid, Lujain K. Alhelali, Huoming Zhang, Dalila Bensaddek, Ebtehal Alsolme, Ali D. Al-Otaibi, Mohammed M. Saleh, Meshal K. Alrashed, Osama Yousef Muthaffar, Eissa A. Faqeih, Nouf N. Laqtom

## Abstract

Loss-of-function variants in MFSD8 cause a severe, incurable form of Batten disease, yet the molecular function of this lysosomal membrane protein has remained enigmatic. Recent work has linked other Batten disease proteins to the biosynthesis of bis(monoacylglycero)phosphate (BMP), an essential lysosomal lipid, yet how its essential precursor, lysophosphatidylglycerol (LPG), enters lysosomes has remained unresolved. Here, we identify MFSD8 as the missing lysosomal LPG importer, thereby enabling BMP biosynthesis. Lysosome-specific lipidomics in knockout mouse brain and human cells reveal that loss of MFSD8 leads to profound depletion of lysosomal LPG and BMP species. Re-expression of wild-type MFSD8, but not disease-causing missense variants, restores LPG and BMP homeostasis. Isotope-tracing experiments in isolated lysosomes and intact cells demonstrate that MFSD8 directly mediates selective, saturable import of LPG with high specificity for the LPG headgroup and a preference for unsaturated acyl chains. At the cellular level, impaired LPG import upon MFSD8 loss severely compromises lysosomal lipid degradation by depleting multiple lipid-degrading enzymes. Crucially, *in vivo* administration of *S,S*-BMP (22:6/22:6) liposomes to *Mfsd8*-deficient mice replenishes lysosomal BMP, restores the abundance of proteins involved in lipid metabolism, and improves lysosomal lipid degradation. Finally, we show that plasma LPG levels are elevated in *Mfsd8*-deficient mice and patients, establishing circulating LPG as a diagnostic and possible prognostic marker of Batten disease. Together, our study resolves a fundamental step in BMP biosynthesis and links several genetically distinct neurodegenerative diseases into a unified metabolic pathway.

## INTRODUCTION

Neuronal ceroid lipofuscinoses (NCLs) are a class of devastating inherited neurodegenerative disorders. ^1,2^ Biallelic mutations in *MFSD8*, encoding the lysosomal membrane protein major facilitator superfamily domain-containing protein 8 (MFSD8), cause CLN7-disease, a severe and currently incurable late-infantile form of NCL characterized by progressive neurological deterioration and premature death. ^3^ More than 50 disease-associated *MFSD8* variants have been reported, with no single predominant mutation. ^4,5^ Despite nearly two decades of research since its identification as a disease-causing gene, the biochemical function of MFSD8 remains enigmatic. ^3^ MFSD8 belongs to the major facilitator superfamily (MFS), one of the largest families of membrane transporters, whose members transport diverse solutes through uniport, ion-coupled symport or antiport, and solute exchange. ^6^ Although MFSD8 has been reported to exhibit lysosomal chloride channel activity, the identity of its physiological substrates remains unknown. ^7^ Its mode and direction of transport, and how this process contributes to lysosomal homeostasis and neuronal function, remain unresolved.

A growing body of biochemical evidence has linked several NCL-associated proteins to the metabolism of BMP, a phospholipid highly enriched in lysosomal intraluminal vesicles. ^8–12^ BMP possesses a distinctive *S,S* stereochemical configuration, comprising two monoacylglycerol moieties linked through their *sn-1* positions by a shared phosphate group, with fatty acyl chains predominantly esterified at the *sn-2* and *sn-*2′ positions. ^13,14^ Unlike the conventional *sn*-glycero-3-phosphate backbone of other mammalian glycerophospholipids, this unusual architecture is thought to confer resistance to phospholipase-mediated degradation in the acidic lysosomal environment. ^15,16^ BMP also provides a negatively charged membrane surface that facilitates interactions between lipid substrates, lysosomal hydrolases, and their cofactors. ^17–19^ Consequently, disruption of BMP homeostasis may impair the structural integrity of lysosomal intraluminal membranes and the activity of lipid-degrading enzymes. ^17^

The importance of BMP in lysosomal lipid degradation, together with its altered abundance in several forms of NCL, has prompted efforts to define its biosynthetic pathway. Recent biochemical discoveries have implicated at least two NCL-associated proteins, CLN8 and CLN5, in distinct steps of BMP biosynthesis. CLN8, an ER membrane protein, catalyzes the acylation of glycerophosphoglycerol (GPG) to generate *S,S*-LPG, while CLN5 utilizes LPG as a precursor for BMP biosynthesis within lysosomes. ^8,9^ Despite these advances, how LPG reaches the lysosomal lumen remains unknown, suggesting the involvement of a hitherto unidentified lysosomal transporter.

Given the emerging connection between NCL-associated proteins and BMP metabolism, we sought to determine whether loss of MFSD8, a putative lysosomal transporter whose molecular function remains poorly understood, similarly disrupts lysosomal BMP homeostasis.

To address these questions, we performed lysosome-specific lipidomic profiling in the brains of newly developed *Mfsd8*-deficient LysoTag mice, revealing a massive depletion of lysosomal LPG species and their corresponding BMPs. Isotope-tracing experiments using isolated lysosomes further demonstrated a critical role for MFSD8 in lysosomal LPG uptake. Consistently, human MFSD8-knockout (MFSD8-KO) cells supplied with extracellular isotope-labeled LPG exhibited markedly reduced lysosomal levels of labeled LPG and its BMP derivatives, despite comparable whole-cell LPG uptake. Furthermore, disease-causing MFSD8 missense variants linked to different ages of disease onset displayed distinct impairments in BMP homeostasis, suggesting a relationship between MFSD8 biochemical function and the age of disease onset. Notably, elevated plasma LPG in *Mfsd8*-deficient mice suggests its potential as a circulating biomarker with diagnostic and prognostic value.

Together, these findings identify selective lysosomal LPG transport as a previously uncharacterized step in BMP biosynthesis and establish MFSD8 as the critical determinant of lysosomal LPG availability, providing a mechanistic link between CLN7 disease and the BMP biosynthetic pathway involving other NCL-associated proteins.

## RESULTS

### 1. Loss of MFSD8 depletes lysosomal BMP and its precursor LPG *in vivo*

To examine the role of MFSD8 in lysosomal BMP homeostasis, we first determined the consequences of its loss on lysosomal lipid composition *in vivo*. To this end, *Mfsd8*-deficient mice (*Mfsd8*^−/−^) were bred into our LysoTag mouse model, which carries a Cre-dependent TMEM192-3×HA transgene (LysoTag allele) that enables selective immunopurification of intact lysosomes. The resulting mice carried a single copy of the LysoTag allele and were either wild-type (*Mfsd8*^+/+^), heterozygous (*Mfsd8*^+/−^), or homozygous (*Mfsd8*^−/−^) for the *Mfsd8* knockout allele. We then immunopurified intact lysosomes from the brain, a major site of pathology in CLN7, for untargeted lipidomic profiling. Principal-component analysis (PCA) revealed a clear separation of lysosomal lipidomes between *Mfsd8*^+/−^ and *Mfsd8*^−/−^ mice, whereas whole-brain lipidomes showed only modest differences (Figure 1A). This separation was unlikely to reflect differences in the abundance of isolated lysosomes, as comparable levels of TMEM192-3×HA, LAMP1, LAMP2, CTSB, and CTSD were detected across genotypes (Figure S1A). Examination of the lipids underlying this separation revealed a marked depletion of BMP species in *Mfsd8*^−/−^ lysosomes (Figure 1B and Table S1). For volcano plot visualization, undetected lipid species were assigned an intensity equivalent to one-fifth of the detection limit to enable calculation of log_2_ fold changes. Among the depleted BMP species, those containing 22:6 and 18:1 acyl chains were particularly prominent, consistent with previous reports of brain BMP composition. ^20,21^ Targeted lipidomic analysis, with lipid identities confirmed using authentic standards, MS/MS fragmentation, and chromatographic separation where applicable (Figure S1B), revealed marked depletion of eighteen BMP species, including BMP (22:6/22:6), BMP (22:6/22:4), BMP (18:1/18:1), BMP (18:1/18:2), and BMP (16:0/18:1), in *Mfsd8*^−/−^ lysosomes. In contrast, BMP levels were comparable between *Mfsd8*^+/+^ and *Mfsd8*^+/−^ lysosomes (Figure 1E).

**Figure 1.**
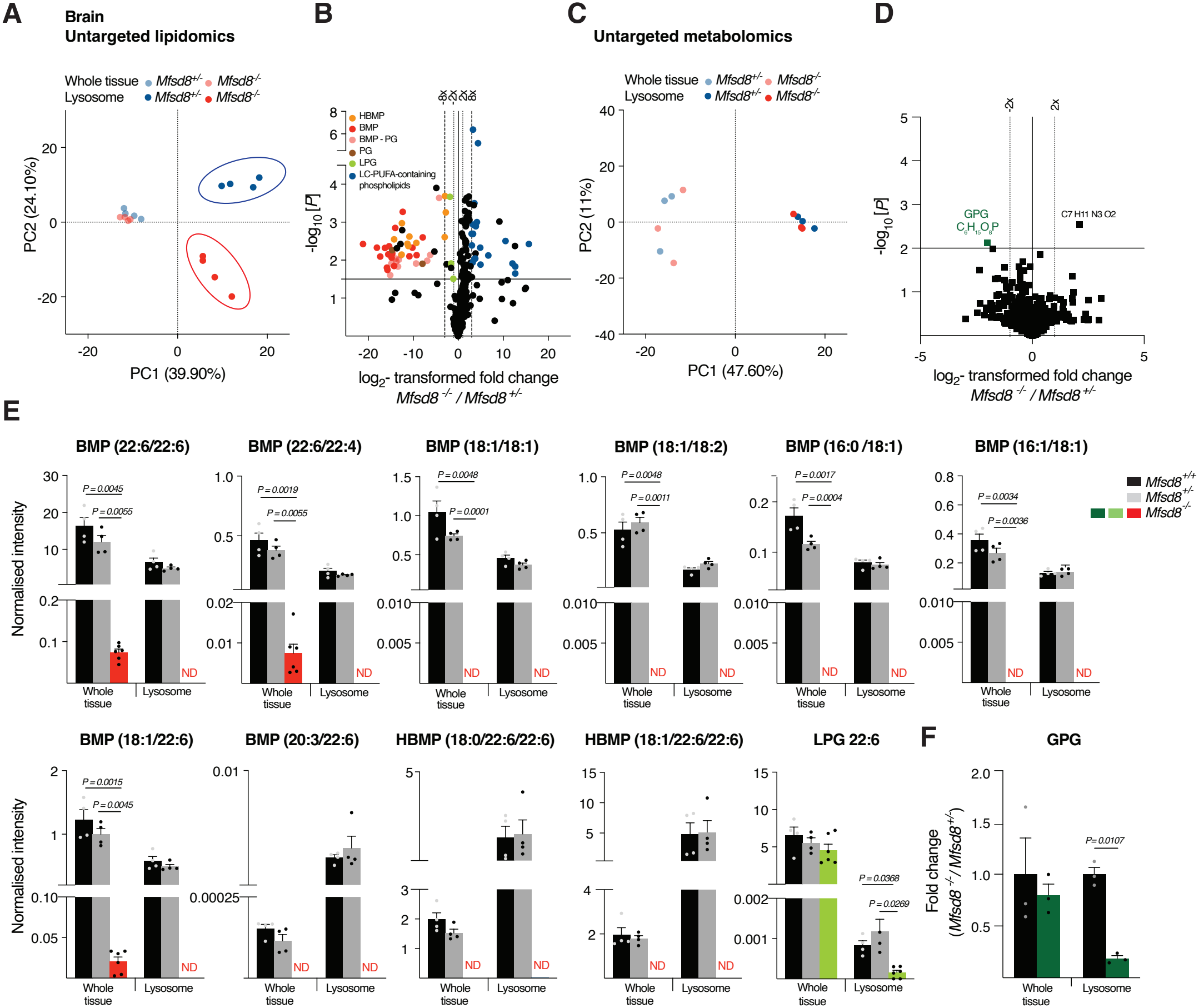
Loss of MFSD8 depletes BMP and its biosynthetic precursors LPG. **(A)** Principal component analysis (PCA) of 348 lipid features identified by untargeted lipidomics in whole-brain tissue and immunopurified lysosomes from *Mfsd8*^+/−^ control and *Mfsd8*^−/−^ male mice, aged 11-13 weeks. Each point represents an individual biological replicate, with the percentages of variance explained by PC1 and PC2 indicated. **(B)** Volcano plot showing differential abundance of lipid features in immunopurified brain lysosomes from *Mfsd8*^−/−^ male mice relative to *Mfsd8*^+/−^ controls, aged 11-13 weeks. The x-axis represents log_2_-transformed fold change, and the y-axis represents −log_10_-transformed P values. Selected lipid classes are highlighted: bis(monoacylglycero)phosphate (BMP, red), tentatively annotated BMP (light red), hemi-bis(monoacylglycero)phosphate (HBMP, orange), phosphatidylglycerol (PG, purple), lysophosphatidylglycerol (LPG, green), and long-chain polyunsaturated phospholipids (blue). **(C)** Principal component analysis (PCA) of untargeted polar metabolomic profiles comprising 515 detected features in whole-brain tissue and immunopurified lysosomes from *Mfsd8*^+/−^ and *Mfsd8*^−/−^ mice **(D)** Volcano plot showing differential abundance of polar metabolomic features in brain lysosomes from *Mfsd8*^−/−^ mice relative to controls. Glycerophosphoglycerol (GPG) is highlighted in green. **(E)** Abundance of selected BMP, HBMP, and LPG molecular species in whole-brain tissue and immunopurified lysosomes from control (*Mfsd8*^+/+^ and *Mfsd8*^+/−^) and *Mfsd8*^−/−^ mice. Lipid abundance is expressed as normalized intensity relative to the total lipid signal after background subtraction using samples from mice lacking the LysoTag transgene. Data are presented as mean ± SEM (two-tailed unpaired *t*-test); *n* = 4 biologically independent control mice and *n* = 6 *Mfsd8*^−/−^ female mice, aged 17–21 weeks. Data are representative of three independent experiments. ND, not detected. **(F)** Relative abundance of GPG in whole-brain tissue and immunopurified lysosomes from *Mfsd8*+/− control and *Mfsd8*−/− male mice, aged 10-13 weeks. Values are expressed as fold change relative to the corresponding control group. Data are presented as mean ± SEM (two-tailed unpaired *t*-test); *n* = 3 biologically independent mice per group.

Additional lipid species could not be conclusively distinguished as BMP or phosphatidylglycerol (PG) due to the lack of corresponding authentic standards and were therefore annotated as BMP/PG (Figure 1B and Table S1). Hemi-BMP (HBMP) species containing 22:6 acyl chains, including HBMP (18:0/22:6/22:6) and HBMP (18:1/22:6/22:6), were also markedly depleted in *Mfsd8*^−/−^ lysosomes (Figures 1B and 1E; Table S1), mirroring the depletion of BMP species.

Having established that MFSD8 loss depletes lysosomal BMP, we next investigated whether its precursor, LPG, was similarly depleted. Targeted lipidomic analysis confirmed a reproducible reduction in lysosomal LPG 22:6 (Figure 1E). Other LPG species, including LPG 20:4, 18:1, and 18:2, were also significantly reduced when detected, with these reductions observed in at least two of three independent experiments, although their low basal abundance may have limited consistent detection across experiments (Figure S1C). To confirm their molecular identities, we compared LPG 22:6 and LPG 18:1 with authentic standards (Figure S1D). Despite this pronounced lysosomal reduction, LPG levels remained largely preserved in whole-brain tissue, suggesting that MFSD8 loss selectively affects lysosomal LPG availability rather than overall tissue abundance (Figure 1E and S1C). Importantly, the acyl-chain compositions of depleted LPG species broadly mirrored those of the depleted BMP species, consistent with a potential link between lysosomal LPG availability and BMP biosynthesis.

Given that BMP synthesis from LPG has been proposed to release GPG as a byproduct, we next examined our untargeted metabolomic data to determine whether MFSD8 loss alters lysosomal GPG levels and broader metabolite homeostasis. PCA revealed no clear separation between the lysosomal metabolomic profiles of *Mfsd8*^+/−^ and *Mfsd8*^−/−^ mice (Figure 1C). Despite the absence of broad metabolomic changes, GPG emerged as one of the most consistently depleted metabolites in *Mfsd8*^−/−^ lysosomes (Figure 1D and Table S2). Its identity was further validated against an authentic standard (Figure S1E).

To assess whether these alterations extend beyond the brain, we profiled liver lysosomes and observed similar depletion of BMP and LPG species in *Mfsd8*^−/−^ mice (Figures S1F–S1H and Table S3), indicating that MFSD8 loss disrupts lysosomal BMP and LPG homeostasis across tissues *in vivo*.

Together, these findings reveal a coordinated reduction in lysosomal LPG, BMP, and GPG upon MFSD8 loss, supporting a role for MFSD8 in maintaining lysosomal LPG availability for BMP biosynthesis.

### 2. MFSD8 maintains lysosomal LPG availability and BMP homeostasis in human cells

To determine whether the lysosomal lipid alterations observed in *Mfsd8*^−/−^ mice were directly associated with MFSD8 loss, we generated two independent monoclonal MFSD8-KO HEK293T cell lines using different single-guide RNAs (sgRNAs), together with a non-targeting control (sg*NTC*) (Figures 2A and S2A). We then re-expressed WT human MFSD8 in both KO clones and confirmed its lysosomal localization by immunofluorescence (Figures 2B and S2B). Lysosomes were subsequently immunopurified from control, MFSD8-KO, and WT MFSD8-rescued cells for untargeted lipidomic and metabolomic profiling.

**Figure 2.**
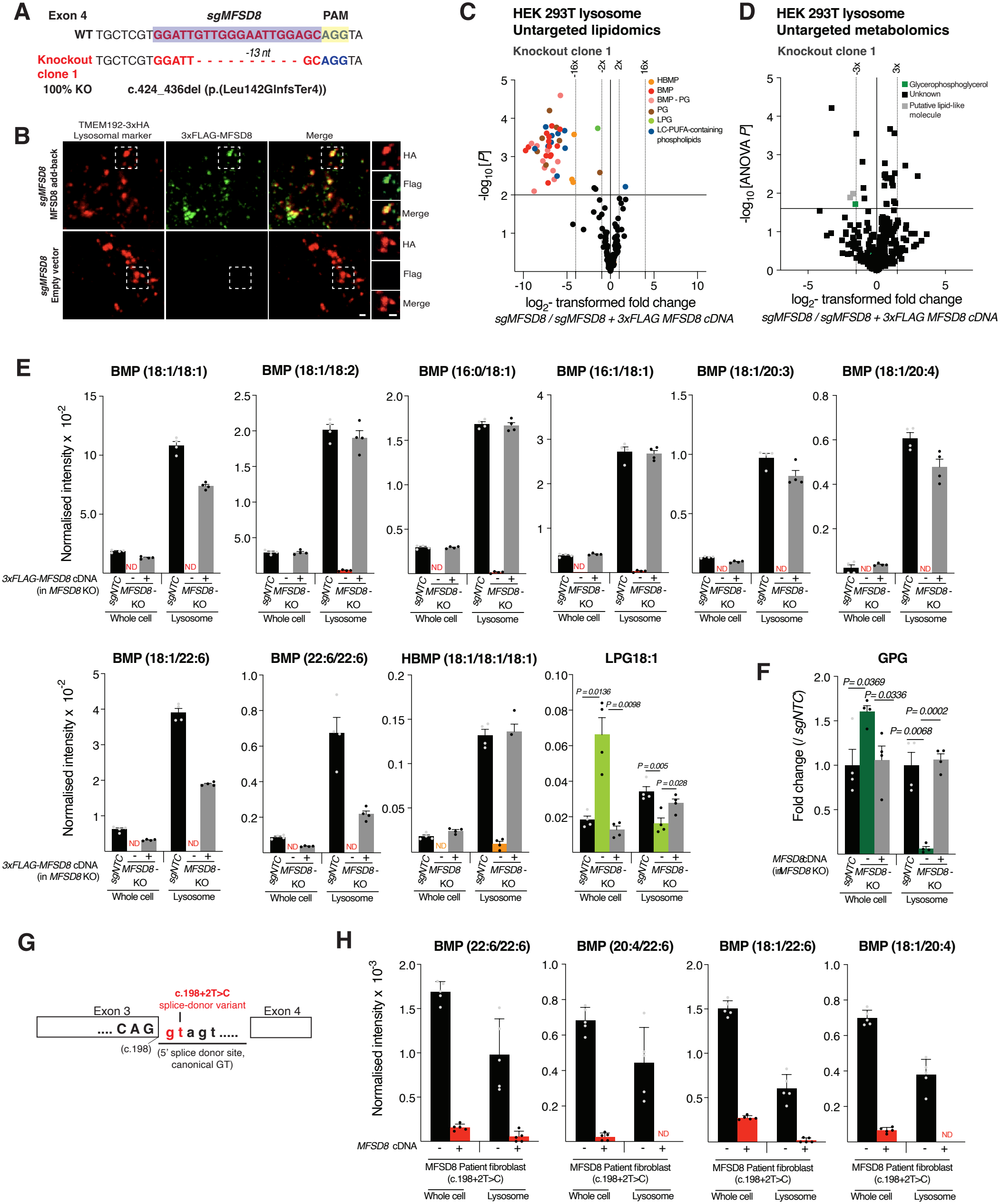
MFSD8 loss disrupts lysosomal BMP homeostasis in human cells and is rescued by MFSD8 re-expression. **(A)** CRISPR–Cas9-mediated disruption of *MFSD8* in HEK293T cells. Schematic showing the sgRNA target sequence in exon 4 and the 13-nucleotide deletion identified in knockout clone 1, resulting in a frameshift mutation. **(B)** Immunofluorescence analysis showing lysosomal localization of re-expressed 3×FLAG-MFSD8 in MFSD8-KO HEK293T cells. MFSD8 and lysosomes were detected using antibodies against the FLAG epitope and the lysosomal marker TMEM192-3×HA, respectively. Insets show magnified views of the indicated regions. Scale bars, 5 µm; enlarged insets, 2 µm. Representative images from three independent experiments are shown. **(C)** Volcano plot showing differential abundance of lipidomic features in immunopurified lysosomes from MFSD8-KO HEK293T cells (clone 1) relative to cells re-expressing 3×FLAG-MFSD8. Selected lipid classes are highlighted: BMP (red), tentatively annotated BMP (light red), HBMP (orange), PG (purple), LPG (green), and long-chain polyunsaturated phospholipids (blue). **(D)** Volcano plot showing differential abundance of polar metabolomic features in immunopurified lysosomes from *MFSD8*-KO HEK293T cells (clone 1) relative to cells re-expressing WT MFSD8. GPG is highlighted in green. **(E)** Abundance of selected BMP, HBMP, and LPG molecular species in whole-cell extracts and immunopurified lysosomes from *MFSD8*-KO HEK293T cells (clone 1), with or without re-expression of 3×FLAG-MFSD8. Lipid abundance is expressed as normalized intensity. Data are presented as mean ± SEM. Data are representative of three independent experiments. ND, not detected. **(F)** Relative abundance of GPG in whole-cell extracts and immunopurified lysosomes from MFSD8-KO HEK293T cells (clone 1), with or without 3×FLAG-MFSD8 re-expression. Values are expressed as fold change relative to the corresponding sg*NTC* control. Data are presented as mean ± SEM. **(G)** Schematic of the *MFSD8* splice-donor variant c.198+2T>C, identified in patient-derived fibroblasts, showing its location at the exon 3–intron 3 boundary. **(H)** Abundance of selected BMP molecular species in whole-cell extracts and immunopurified lysosomes from patient-derived *Mfsd8*-deficient fibroblasts carrying the c.198+2T>C variant, with or without WT MFSD8 re-expression. Lipid abundance is expressed as normalized intensity. Data are presented as mean ± SEM. Data are representative of three independent experiments. ND, not detected.

Lysosomal lipidomics revealed marked depletion of multiple BMP species in MFSD8-KO cells, particularly those containing 18:1 acyl chains (Figures 2C and S2C; Tables S4 and S6). The predominance of 18:1-containing species is consistent with the enrichment of monounsaturated fatty acids previously reported in cultured cells. ^22^ Notably, BMP (18:1/18:1), BMP (18:1/18:2), BMP (16:0/18:1), BMP (16:1/18:1), BMP (18:1/20:3), BMP (18:1/20:4), BMP (18:1/22:6), and BMP (22:6/22:6) were markedly depleted in MFSD8-KO lysosomes, with their levels restored following WT MFSD8 re-expression (Figures 2E and S2E). Similarly, several 18:1-containing HBMP species, including HBMP (18:1/18:1/18:1), exhibited a comparable lysosomal depletion and rescue pattern (Figure 2E).

We next examined whether MFSD8 loss also affected lysosomal LPG levels. Lysosomal LPG 18:1 levels were reduced by ∼ 50% in MFSD8-KO cells and restored upon WT MFSD8 re-expression (Figures 2E and S2E). Interestingly, despite its lysosomal reduction, whole-cell LPG 18:1 levels increased 3- to 4-fold in both independent MFSD8-KO clones, an effect reversed by WT MFSD8 re-expression. These results suggest that MFSD8 loss impairs lysosomal LPG uptake, leading to elevated LPG levels outside lysosomes.

Untargeted metabolomics further revealed marked depletion of GPG in MFSD8-KO lysosomes, with levels restored upon WT MFSD8 re-expression (Figures 2D, 2F, S2D, and S2F; Tables S6 and S7).

To extend these findings to a clinically validated CLN7 patient, we examined immortalized patient-derived fibroblasts carrying the pathogenic MFSD8 homozygous splice-donor variant c.198+2T>C (Figure 2G). ^23^ In these cells, re-expression of WT MFSD8 restored the levels of multiple BMP species, further supporting its role in BMP homeostasis (Figure 2H). However, LPG species and GPG could not be reliably quantified in fibroblast-derived lysosomes.

These results establish a critical role for MFSD8 in lysosomal BMP homeostasis and suggest that MFSD8 may facilitate the import of LPG into lysosomes, where it serves as a precursor for BMP biosynthesis.

### 3. MFSD8 mediates selective LPG uptake in isolated lysosomes

Based on its predicted transport function and the marked reduction in lysosomal LPG species upon MFSD8 loss, we hypothesized that MFSD8 mediates LPG import into lysosomes, thereby supplying an obligate precursor for BMP biosynthesis. To test this, we immunopurified intact lysosomes from whole livers of *Mfsd8*^+/−^ and *Mfsd8*^−/−^ mice. Comparable lysosomal isolation across genotypes was supported by immunoblot analysis of proteins LAMP1 and the lysosomal protease CTSD (Figure 3B). Isolated lysosomes were then incubated with 30 µM deuterium-labeled LPG 22:6 (d5-LPG 22:6; Figure S4A) for up to 30 min. Following incubation, lysosomal lipids were extracted for targeted LC-MS/MS quantification of d5-LPG 22:6 uptake and its conversion into d5-labeled BMP species containing the 22:6 acyl chain derived from d5-LPG 22:6, paired with a second acyl chain (Figure 3A). Lysosomal d5-LPG 22:6 levels increased markedly over 20 min in lysosomes containing MFSD8, reaching ∼20-fold above background, whereas little to no accumulation was observed in lysosomes lacking MFSD8 (Figure 3C). Importantly, unlabeled LPG 22:6 competed with d5-LPG 22:6 uptake, further supporting MFSD8-dependent lysosomal import (Figure 3C). We next examined whether the imported LPG was incorporated into BMP. Total d5-BMP increased ∼10-fold in *Mfsd8*^+/−^ lysosomes but remained largely undetectable in *Mfsd8*^−/−^ lysosomes (Figure 3D). Analysis of individual species revealed the formation of multiple labeled BMP products, including d5-BMP (22:6_20:2), d5-BMP (22:6_22:6), and d5-BMP (22:6_18:1), with distinct formation kinetics (Figure 3E). Notably, labeled BMP products appeared early during incubation, preceding a substantial increase in lysosomal d5-LPG (Figures 3C–3E), suggesting that imported LPG is rapidly incorporated into BMP. This temporal pattern suggests that imported LPG is initially rapidly incorporated into BMP, with subsequent increases in lysosomal LPG reflecting import exceeding its rate of conversion. These findings further support a model in which MFSD8 is sufficient to facilitate lysosomal LPG import to sustain BMP biosynthesis.

**Figure 3.**
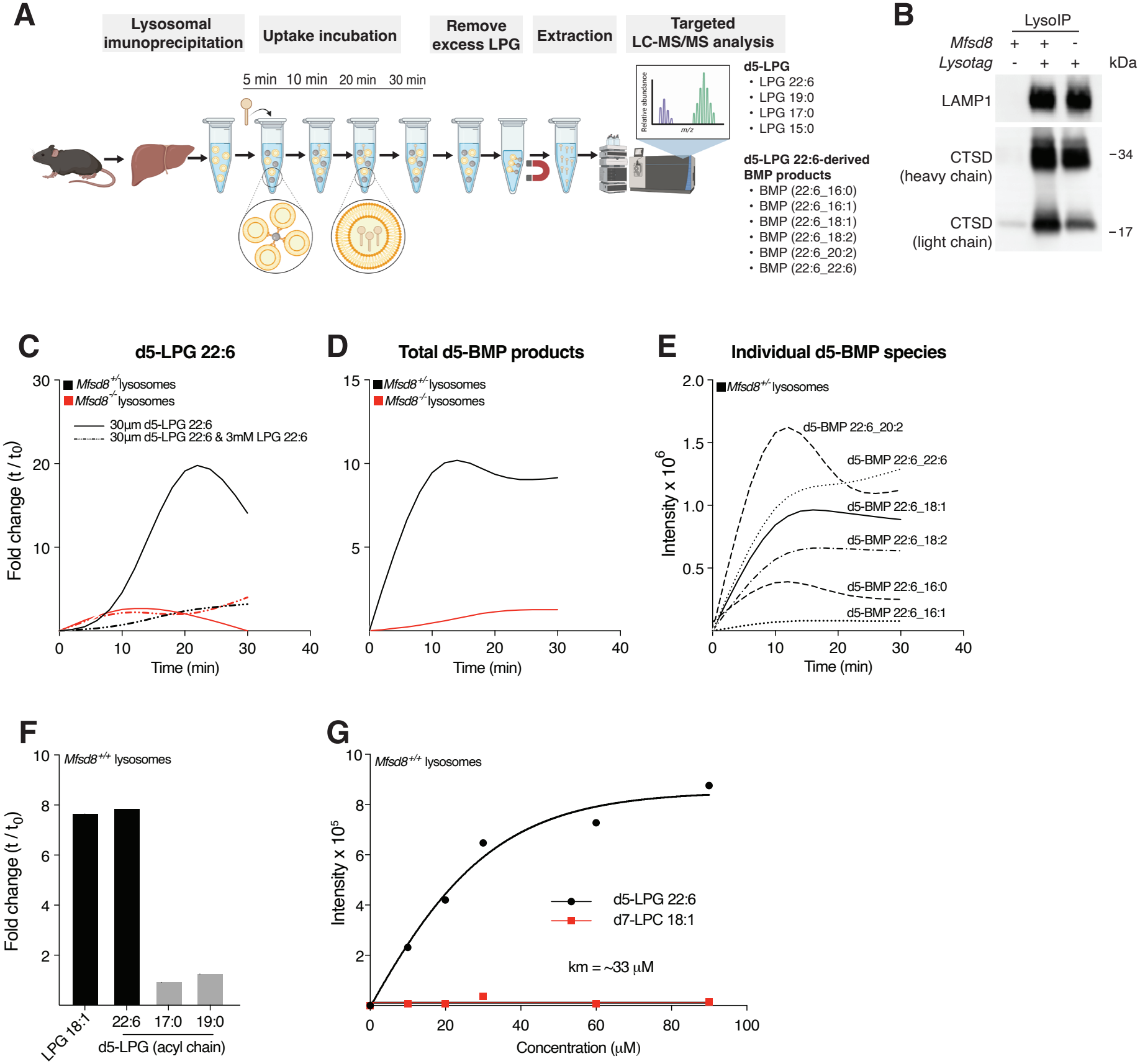
MFSD8 is required for lysosomal uptake of LPG and its subsequent incorporation into BMP. **(A)** Schematic of the lysosomal LPG uptake assay. Lysosomes were immunopurified from mouse liver and incubated with deuterium-labeled LPG (d5-LPG 22:6) for the indicated times (5–30 min). Following incubation, excess LPG was removed, and lysosomal lipids were extracted and analyzed by targeted LC-MS/MS to quantify d5-LPG species and newly synthesized d5-BMP molecular species. **(B)** Representative immunoblot analysis of LAMP1 and cathepsin D (CTSD; heavy and light chains) in LysoIP-purified lysosomes from *Mfsd8*^+/−^ and *Mfsd8*^−/−^ mice. **(C)** Uptake of d5-LPG 22:6 in immunopurified liver lysosomes from *Mfsd8*^+/−^ control and *Mfsd8*^−/−^ mice following incubation with 30 μM d5-LPG 22:6, with or without 3 mM unlabeled LPG 22:6. Values are expressed as fold change relative to the initial time point (t/t□). Data shown are from one representative experiment of three independent experiments. **(D)** Time-dependent formation of total d5-BMP products in immunopurified liver lysosomes from *Mfsd8*^+/−^ control and *Mfsd8*^−/−^ mice following incubation with d5-LPG 22:6. Values are expressed as fold change relative to the initial time point (t/t□). Data shown are from one representative experiment of three independent experiments. **(E)** Time-dependent formation of individual d5-BMP molecular species in immunopurified liver lysosomes from control mice following incubation with d5-LPG 22:6. The detected products include d5-BMP 22:6/16:0, 22:6/16:1, 22:6/18:1, 22:6/18:2, 22:6/20:2, and (22:6/22:6). Abundance is expressed as MS signal intensity. **(F)** Uptake of d5-LPG species containing different fatty acyl chains (18:1, 22:6, 17:0, and 19:0) by immunopurified lysosomes from control mice following a 5-min incubation with 30 μM LPG. Values are expressed as fold change relative to the initial time point (t/t□). **(G)** Concentration-dependent uptake of d5-LPG 22:6 in immunopurified liver lysosomes following a 1-min incubation with increasing substrate concentrations. d7-LPC 18:1 was included as a control to assess substrate specificity for the LPG headgroup. Lipid abundance was quantified by LC-MS/MS peak area and plotted against the corresponding substrate concentrations. The apparent Michaelis constant (K□ ≈ 33 μM) for d5-LPG 22:6 was determined by nonlinear regression using a saturable kinetic model. Each concentration was tested in two independent experiments.

To determine whether MFSD8-dependent LPG uptake is influenced by acyl-chain composition, we compared the uptake of unsaturated d5-LPG 22:6 and LPG 18:1 with that of saturated d5-LPG 17:0 and d5-LPG 19:0, each at 30 µM. Both unsaturated LPG species exhibited greater MFSD8-dependent uptake than their saturated counterparts (Figure 3F), indicating a preference for unsaturated acyl chains.

We next examined the concentration dependence of LPG uptake by incubating isolated lysosomes with increasing concentrations of d5-LPG 22:6 (10–90 µM). Uptake increased with substrate concentration and approached saturation, yielding an apparent K□ of ∼ 33 µM (Figure 3G), consistent with a saturable transport process. In contrast, no detectable uptake of deuterium-labeled lysophosphatidylcholine (d7-LPC 18:1) was observed, despite efficient uptake of LPG 18:1 (Figure 3G), supporting selectivity for the LPG headgroup.

Collectively, these findings establish that MFSD8 is required for efficient lysosomal LPG import, with a preference for unsaturated acyl chains and selectivity for the LPG headgroup, thereby supporting BMP biosynthesis.

### 4. MFSD8 is required for lysosomal uptake of extracellular LPG in human cells

Although LPG is present extracellularly, whether it enters cells in its intact form and the processes mediating its uptake remain poorly understood. ^24^ Having established that MFSD8 mediates LPG import into isolated lysosomes, we next investigated whether extracellular LPG could enter intact cells and reach lysosomes through MFSD8-dependent lysosomal import.

To address this, MFSD8-KO cells, with or without re-expression of WT MFSD8, were serum-starved for 2 h, followed by incubation with 30 µM d5-LPG 22:6 for 5, 10, 15, or 30 min. At each time point, lysosomes were immunopurified, and d5-LPG and its derived d5-labeled BMP species were quantified in whole-cell and lysosomal fractions by targeted LC-MS/MS (Figure 4A). Because LPG is rapidly converted into BMP following lysosomal entry, we estimated total lysosomal d5-LPG uptake by combining lysosomal d5-LPG and its derived d5-BMP products to account for rapid conversion and normalized to cellular d5-LPG uptake to distinguish lysosomal import from differences in cellular uptake (Figure 4A).

**Figure 4.**
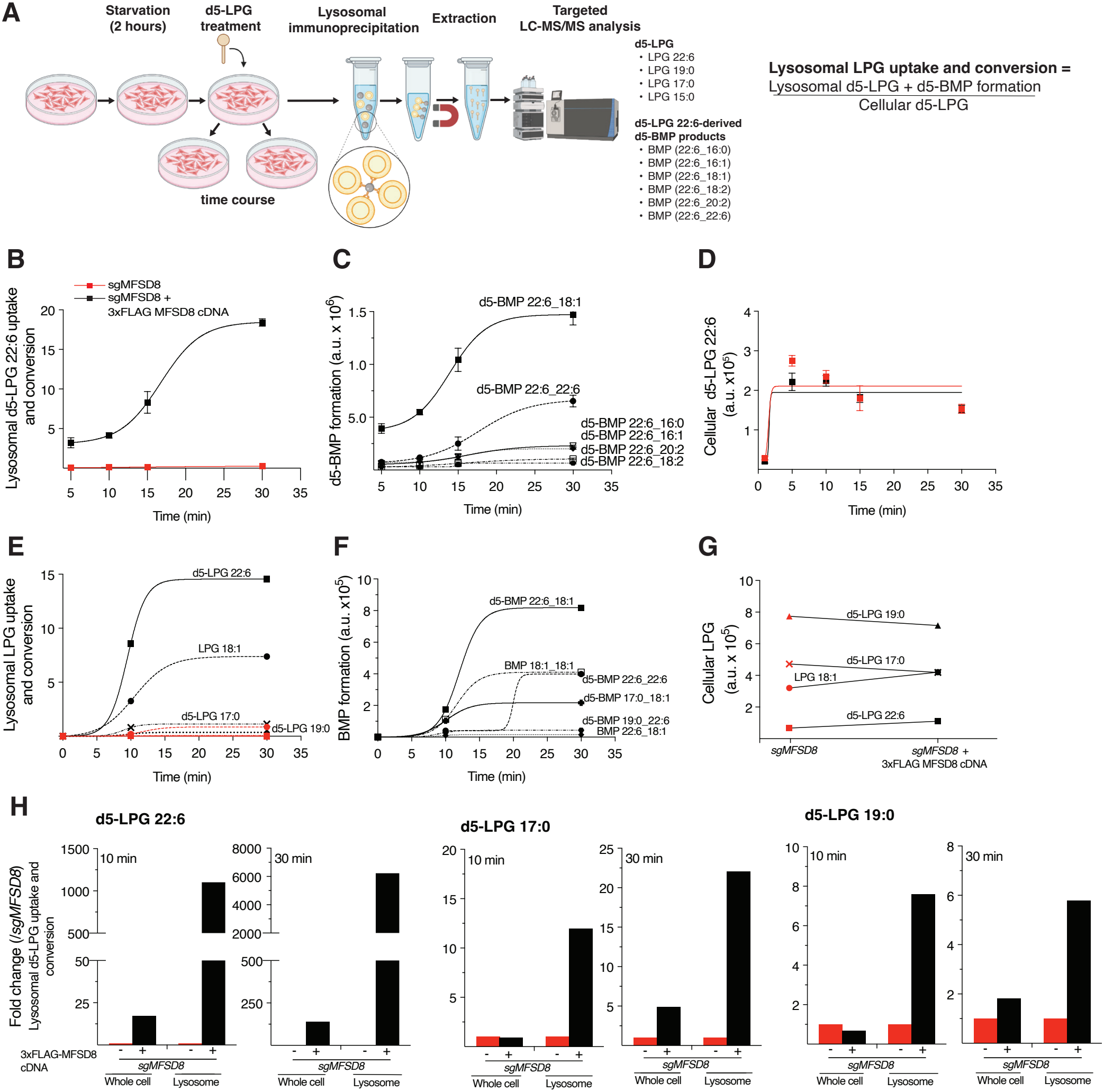
MFSD8 promotes lysosomal uptake of extracellular LPG and its conversion to BMP in human cells. **(A)** Schematic of the cell-based LPG uptake assay. *MFSD8*-KO HEK293T cells, with or without re-expression of 3×FLAG-MFSD8, were starved for 2 h before incubation with deuterium-labeled LPG (d5-LPG) for the indicated times. Following treatment, lysosomes were immunopurified, and lipids were extracted from whole-cell and lysosomal fractions for targeted LC-MS/MS analysis of d5-LPG species and their derived BMP products. **(B)** Time-dependent lysosomal uptake and conversion of d5-LPG 22:6 in MFSD8-KO HEK293T cells (clone 1), with or without re-expression of 3×FLAG–MFSD8, following incubation with 30 µM d5-LPG 22:6. Relative lysosomal uptake and BMP formation were calculated as the combined MS signals of lysosomal d5-LPG 22:6 and its d5-BMP derivatives, normalized to cellular d5-LPG 22:6 uptake. Data are presented as mean ± SEM (*n*= 4 replicates per condition) and are representative of three independent experiments. **(C)** Time-dependent formation of individual d5-BMP molecular species in immunopurified lysosomes from MFSD8-KO HEK293T cells re-expressing 3×FLAG–MFSD8 following incubation with 30 µM d5-LPG 22:6. BMP species are indicated by their fatty acyl compositions, with the exogenously supplied LPG-derived fatty acyl chain listed first for clarity. The order of fatty acyl chains does not imply positional or stereochemical assignment. Abundances are expressed as MS signal intensities (a.u. × 10□). Data are presented as mean ± SEM. **(D)** Time-dependent cellular uptake of d5-LPG 22:6 in MFSD8-KO HEK293T cells, with or without re-expression of 3×FLAG–MFSD8, following incubation with 30 µM d5-LPG 22:6. Abundances are expressed as MS signal intensities (a.u. × 10□). Data are presented as mean ± SEM. **(E)** Time-dependent lysosomal uptake and conversion of LPG species containing different fatty acyl chains (22:6, 18:1, 17:0, and 19:0) in MFSD8-KO HEK293T cells re-expressing 3×FLAG–MFSD8. Cells were incubated with 10 µM of the indicated LPG species. Relative lysosomal uptake and BMP formation were calculated from the combined MS signals of lysosomal LPG and its corresponding BMP derivatives, normalized to cellular uptake of each LPG species. **(F)** Time-dependent formation of individual BMP molecular species in immunopurified lysosomes from MFSD8-KO HEK293T cells re-expressing 3×FLAG–MFSD8 following incubation with the indicated LPG species (10 µM). BMP species are indicated by their fatty acyl compositions, following the nomenclature described in (C). Abundances are expressed as MS signal intensities (a.u. × 10□). **(G)** Cellular abundance of LPG species containing different fatty acyl chains (22:6, 18:1, 17:0, and 19:0) in MFSD8-KO HEK293T cells, with or without re-expression of 3×FLAG–MFSD8, following incubation with the corresponding LPG species (10 µM). Values represent the mean abundance across the 10- and 30-min time points and are expressed as MS signal intensities (a.u. × 10□). **(H)** Fold change in cellular LPG uptake and lysosomal LPG uptake plus BMP formation following MFSD8 re-expression, relative to MFSD8-KO cells, at 10 and 30 min. Cells were treated with d5-LPG 22:6, d5-LPG 17:0, or d5-LPG 19:0. Lysosomal measurements include the corresponding labeled BMP derivatives.

MFSD8 re-expression resulted in a pronounced, time-dependent increase in lysosomal d5-LPG 22:6 uptake, whereas lysosomal d5-LPG 22:6 remained barely detectable in MFSD8-KO cells throughout the 30-min time course (Figure 4B). Among the detected labeled BMP products were d5-BMP (22:6_18:1), d5-BMP (22:6_22:6), d5-BMP (22:6_16:0), d5-BMP (22:6_16:1), d5-BMP (22:6_18:2), and d5-BMP (22:6_20:2) (Figure 4C). In contrast, whole-cell d5-LPG 22:6 levels increased rapidly and remained relatively stable in both MFSD8-KO and rescued cells, indicating comparable cellular uptake of extracellular LPG regardless of MFSD8 expression (Figure 4D). Thus, the marked reduction in lysosomal LPG uptake in MFSD8-KO cells reflects a defect in lysosomal import rather than reduced cellular uptake, further supporting a specific role for MFSD8 in delivering LPG to lysosomes.

To further investigate whether MFSD8-dependent lysosomal LPG uptake is influenced by acyl-chain composition, we compared unsaturated LPG 22:6 and LPG 18:1 with saturated LPG 17:0 and LPG 19:0. MFSD8 re-expression markedly enhanced lysosomal uptake of both unsaturated LPG species, with LPG 22:6 exhibiting the strongest response, whereas saturated LPG 17:0 and LPG 19:0 showed substantially smaller increases (Figure 4E). Furthermore, MFSD8 re-expression enhanced the formation of multiple BMP species derived from the supplied LPG substrates, including d5-BMP (22:6_18:1), d5-BMP (22:6_22:6), d5-BMP (17:0_18:1), and d5-BMP (19:0_22:6) (Figure 4F). Because LPG 18:1 was unlabeled, its uptake and conversion into BMP (18:1_18:1) and BMP (18:1_22:6) were quantified as increases above the endogenous levels of these lipid species in untreated cells (Figure 4F). In contrast, whole-cell LPG levels were largely comparable between MFSD8-KO and rescued cells across the tested species, indicating that differences in lysosomal uptake were not driven by differences in cellular substrate availability (Figure 4G). Together, these findings further confirm the MFSD8-dependent lysosomal uptake of unsaturated LPG species in intact cells, consistent with our observations in isolated lysosomes.

This preference was further highlighted by comparing MFSD8-dependent changes in whole-cell and lysosomal LPG levels. When both d5-LPG 22:6 and its derived BMP products were considered, lysosomal uptake increased more than 1,000-fold at 10 min and 6,000-fold at 30 min following MFSD8 re-expression, compared with approximately 6- to 20-fold increases for saturated LPG species (Figure 4H).

### 5. Disease-associated MFSD8 variants differentially impair lysosomal LPG uptake and BMP homeostasis

To investigate how disease-causal MFSD8 variants affect lysosomal LPG import and BMP homeostasis, we selected six clinically validated variants affecting conserved residues and associated with distinct clinical phenotypes and ages of onset, ranging from early-onset NCL (p.R139H and p.T294K) to later-onset NCL (p.R465W and p.P412L) and adult-onset retinal dystrophy (p.E336Q and p.M454T) (Table S5B and Figure S5C). ^3,4,25–27^ Mapping these variants onto an AlphaFold-predicted MFSD8 structure revealed their distribution across different regions of the protein, with several substitutions predicted to alter local residue interactions (Figures 5A and S5A). We generated MFSD8-KO rescue cell lines expressing GFP-tagged WT MFSD8 or individual patient-derived variants. Live-cell imaging using LysoTracker revealed lysosomal localization of WT MFSD8 and all the variants (Figures 5B and S5D). ^28,29^ These findings suggest that the pathogenic effects of these variants are unlikely to arise primarily from defective lysosomal targeting. We next focused on p.T294K and p.P412L, associated with early- and later-onset NCL, respectively. Immunoblot analysis confirmed comparable expression levels and similar electrophoretic migration patterns between WT MFSD8 and both variants (Figure 5C). Consistent with previous results, CLN5 protein levels were reduced in MFSD8-KO cells but restored to control levels by re-expression of either variant or WT MFSD8 (Figure 5C).^30^

**Figure 5.**
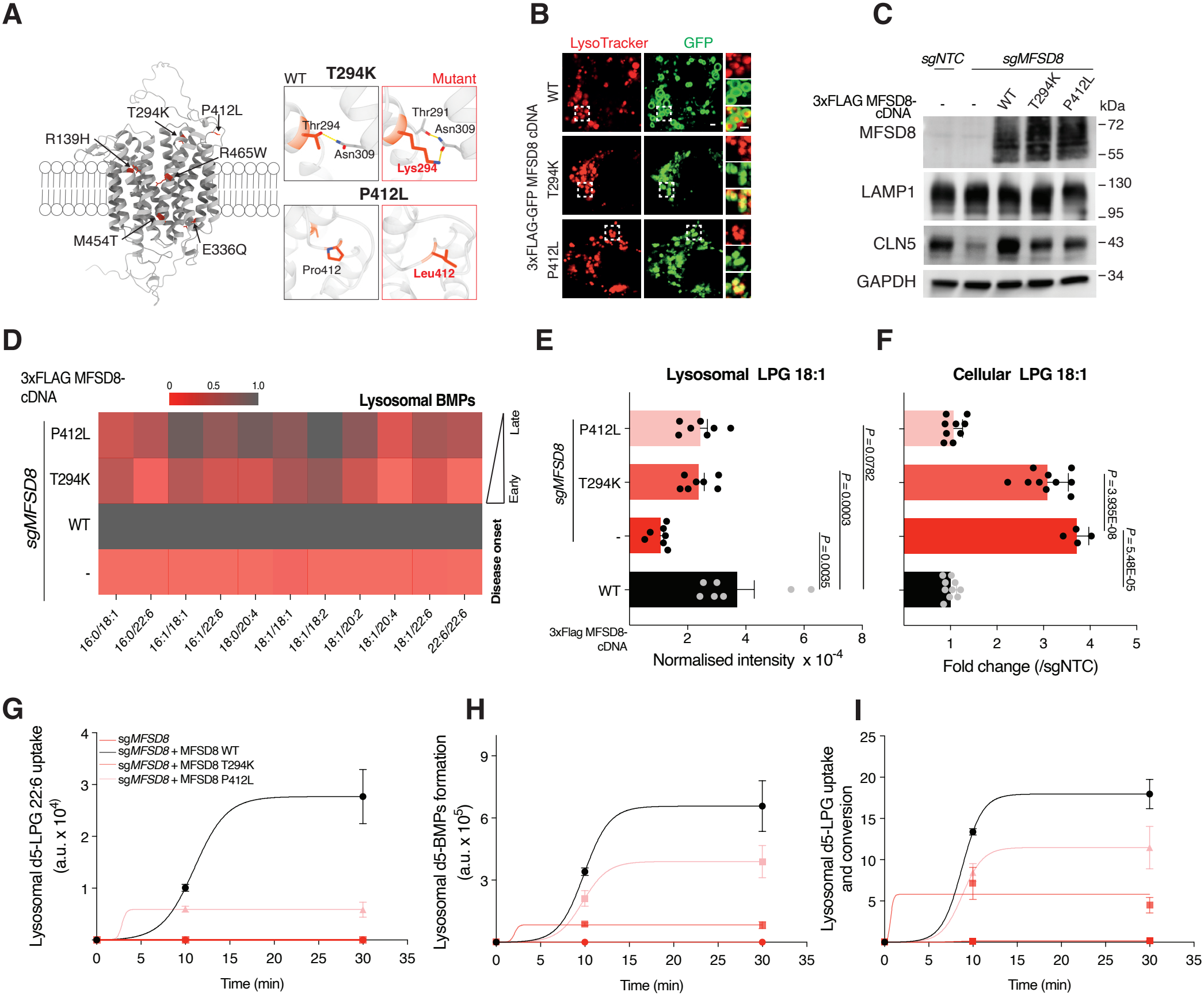
Disease-associated MFSD8 variants differentially affect lysosomal BMP homeostasis and LPG uptake. **(A)** AlphaFold 3-predicted structural model of human MFSD8 highlighting the locations of disease-associated variants p.R139H, p.T294K, p.E336Q, p.P412L, p.M454T, and p.R465W. Enlarged views focus on p.T294K and p.P412L, two variants of particular interest, comparing their positions and neighboring residues in wild-type (WT) and mutant MFSD8 and highlighting predicted changes in local residue interactions. **(B)** Representative live-cell fluorescence images of MFSD8-KO HEK293T cells (clone 1) expressing GFP-tagged WT MFSD8 or the p.T294K and p.P412L variants. Lysosomes were labeled with LysoTracker Red, and GFP fluorescence was used to visualize MFSD8 localization. Enlarged images of the indicated regions are shown on the right. Scale bars, 5 µm; enlarged insets, 2 µm. **(C)** Immunoblot analysis of MFSD8, FLAG, LAMP1, and CLN5 in MFSD8-KO HEK293T cells (sg*MFSD8*) expressing empty vector, WT 3×FLAG–MFSD8, or the p.T294K and p.P412L variants. GAPDH and LAMP1 were used as loading controls. Molecular weights are indicated in kilodaltons (kDa). **(D)** Heatmap showing the relative abundance of individual lysosomal BMP molecular species in MFSD8-KO HEK293T cells expressing empty vector, WT 3×FLAG–MFSD8, or the p.T294K and p.P412L variants. BMP abundances were expressed as fold changes relative to WT MFSD8-rescued cells, which were set to 1 for each BMP species. The color scale represents relative BMP abundance, with species arranged according to their fatty acyl compositions. **(E)** Lysosomal LPG 18:1 abundance in MFSD8-KO HEK293T cells expressing empty vector, WT 3×FLAG–MFSD8, or the p.T294K and p.P412L variants. Values are expressed as normalized MS signal intensities (×10□). Individual data points and mean ± SEM are shown. Statistical significance was determined using an unpaired, two-tailed Student’s *t*-test, with *P* values indicated. **(F)** Cellular LPG 18:1 abundance in MFSD8-KO HEK293T cells expressing empty vector, WT 3×FLAG–MFSD8, or the p.T294K and p.P412L variants. Values are expressed as fold changes relative to non-targeting control cells (sgNTC). Data are presented as mean ± SEM (*n* = 2 biological replicates). Statistical significance was determined using an unpaired, two-tailed Student’s *t*-test. **(G)** Time-dependent lysosomal uptake of d5-LPG 22:6 in MFSD8-KO HEK293T cells expressing empty vector, WT 3×FLAG–MFSD8, or the p.T294K and p.P412L variants. Uptake is expressed as MS signal intensity (a.u. × 10□). Data are presented as mean ± SEM. **(H)** Time-dependent lysosomal d5-BMP formation following incubation with d5-LPG 22:6 in MFSD8-KO HEK293T cells expressing empty vector, WT 3×FLAG–MFSD8, or the p.T294K and p.P412L variants. Values are expressed as MS signal intensities (a.u. × 10□). Data are presented as mean ± SEM. **(I)** Time-dependent lysosomal d5-LPG uptake and d5-BMP formation relative to cellular d5-LPG uptake in MFSD8-KO HEK293T cells expressing empty vector, WT 3×FLAG–MFSD8, or the p.T294K and p.P412L variants. Values are expressed as fold changes relative to sgNTC. Data are presented as mean ± SEM.

Lipidomic analysis revealed that both disease-associated variants partially rescued lysosomal BMP depletion in MFSD8-KO cells, with p.T294K restoring ∼45% and p.P412L ∼70% of WT BMP levels (Figure 5D). Consistent with these findings, lysosomal LPG 18:1 levels were significantly reduced in cells expressing either variant compared with WT MFSD8, with p.T294K exhibiting a more pronounced defect (Figure 5E). In contrast, cellular LPG 18:1 levels were elevated in p.T294K-expressing cells, whereas p.P412L showed no increase (Figure 5F). These findings indicate that disease-associated MFSD8 variants impair lysosomal LPG availability despite preserved or elevated cellular LPG levels.

To directly assess the functional consequences of these variants, we monitored the time-dependent lysosomal uptake of exogenous d5-LPG 22:6 and its subsequent conversion into d5-BMP species. WT MFSD8 markedly enhanced lysosomal d5-LPG uptake and d5-BMP formation (Figures 5G, 5H, and 5I). In contrast, p.T294K exhibited minimal lysosomal d5-LPG uptake and d5-BMP formation, comparable to MFSD8-KO cells, whereas p.P412L retained partial activity, consistent with its greater ability to restore endogenous BMP levels. These results demonstrate that disease-associated MFSD8 variants differentially impair lysosomal LPG uptake and BMP biosynthesis, with p.T294K exhibiting a severe functional defect and p.P412L retaining partial activity, consistent with their differential restoration of lysosomal BMP levels and age of disease onset.

We next performed structural modeling, implicated the conserved residues R153 and R465 in the predicted substrate-binding region of MFSD8 (Figure S5E). Notably, the R465A substitution markedly impaired the restoration of lysosomal BMP levels in MFSD8-KO cells (Figure S5F), supporting the functional importance of R465.

### 6. Exogenous BMP supplementation alleviates lysosomal lipid catabolic defects associated with MFSD8 loss

Given the marked BMP depletion in MFSD8-KO lysosomes, we investigated whether the abundance of lysosomal lipid hydrolases was also altered. Quantitative proteomic analysis of purified brain lysosomes from *Mfsd8*^+/−^ and *Mfsd8*^−/−^ mice revealed reduced abundance of several enzymes involved in lipid catabolism and homeostasis, including SMPD1, ASAH1, GBA, GLA, GLB1, PLA2G15, SMPDL3A, ARSA, PPT1, and PPT2 (Figure 6A). Immunoblotting independently confirmed reduced levels of PLA2G15, ASAH1 and CLN5 (Figure 6B). ^30^ Whether BMP depletion directly contributes to the reduced abundance of these enzymes remains unclear. Consistent with these findings, we next assessed lysosomal lipid degradation. To this end, we prepared lysosomal lysates from the livers of *Mfsd8*^+/−^ and *Mfsd8*^−/−^ mice and assessed the time-dependent hydrolysis of several isotopically labeled lipid substrates, including phosphatidylcholine (PC), sphingomyelin (SM), and glucosylceramide (GlcCer), along with unlabeled GM1 ganglioside (d18:1/24:1).

**Figure 6.**
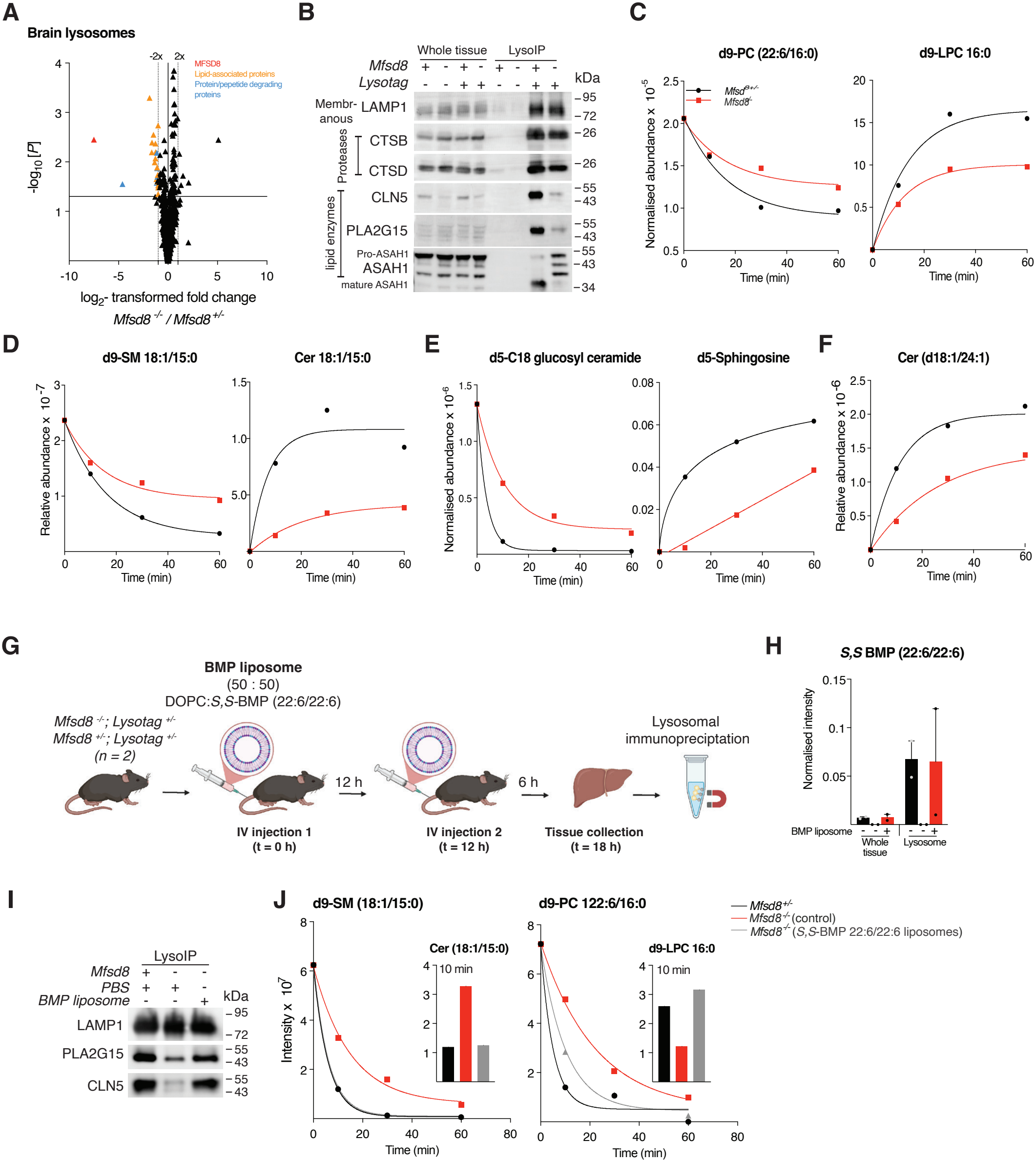
MFSD8 loss compromises lysosomal lipid catabolism, which is rescued by BMP supplementation *in vivo*. **(A)** Volcano plot showing differential protein abundance in immunopurified brain lysosomes from *Mfsd8*^−/−^ and *Mfsd8*^+/−^ mice. Proteins associated with lipid metabolism (orange), protein and peptide degradation (blue), and MFSD8 (red) are highlighted. Dashed vertical lines indicate twofold changes, and the horizontal line indicates *P* = 0.05. Statistical significance was determined using an unpaired, two-tailed Student’s *t*-test. **(B)** Immunoblot analysis of the lysosomal membrane protein LAMP1, proteases CTSB and CTSD, and lipid-metabolizing enzymes CLN5, PLA2G15 and ASAH1 in whole-tissue extracts and immunopurified lysosomes (LysoIP) from *Mfsd8*^+/−^ and *Mfsd8*^−/−^ mice, with or without LysoTag expression. Precursor and mature forms of ASAH1 are indicated. Molecular weights are indicated in kilodaltons (kDa). **(C)** Time-dependent hydrolysis of d9-phosphatidylcholine (d9-PC 22:4/16:0) and formation of d9-lysophosphatidylcholine (d9-LPC 16:0) in liver lysosomal lysates from *Mfsd8*^+/−^ (black) and *Mfsd8*^−/−^ (red) mice. Lysosomal lysates were incubated with the indicated lipid substrates at 37°C for 0, 10, 30, and 60 min. Abundances are presented after background subtraction and normalization to endogenous lipid levels. Lines represent fitted curves of substrate hydrolysis or product formation over time. **(D)** Time-dependent hydrolysis of d9-sphingomyelin (d9-SM 18:1/15:0) and formation of the corresponding ceramide (d18:1/15:0). **(E)** Time-dependent hydrolysis of d5-C18 glucosylceramide (d5-GlcCer) and formation of its downstream degradation product, d5-sphingosine. **(F)** Time-dependent formation of ceramide (d18:1/24:1) following GM1 ganglioside degradation. **(G)** Schematic of the *in vivo* BMP supplementation experiment. *Mfsd8*^−/−^ mice received two intravenous injections of liposomes containing DOPC and *S,S*-BMP (22:6/22:6) at a 50:50 molar ratio, administered 12 h apart. Six hours after the second injection, livers were collected and lysosomes were immunopurified for lipidomic, immunoblot, and functional analyses. PBS-treated mice served as controls (n = 2 per condition). **(H)** Abundance of *S,S*-BMP (22:6/22:6) in whole-liver extracts and immunopurified lysosomes from control and BMP liposome-treated mice. Abundances are expressed as normalized MS signal intensities. **(I)** Immunoblot analysis of LAMP1, PLA2G15, and CLN5 in immunopurified liver lysosomes from PBS-treated *Mfsd8*^+/−^ and *Mfsd8*^−/−^ mice and BMP liposome-treated *Mfsd8*^−/−^ mice. **(J)** Time-dependent hydrolysis of d9-SM (18:1/15:0) and d9-PC in liver lysosomal lysates from PBS-treated *Mfsd8*^+/−^ (black), PBS-treated *Mfsd8*^−/−^ (red), and *S,S*-BMP (22:6/22:6) liposome-treated *Mfsd8*^−/−^ (gray) mice. Insets show the formation of the corresponding ceramide (d18:1/15:0) and d9-LPC (16:0) at 10 min. Lines represent fitted curves of substrate hydrolysis over time.

Hydrolysis of d9-PC (22:6/16:0) and d9-SM (18:1/15:0) was impaired in *Mfsd8*^−/−^ lysates, as evidenced by increased substrate levels and reduced formation of the corresponding d9-LPC and ceramide products (Figures 6C and 6D). Similarly, degradation of d5-C18 GlcCer and GM1 was impaired, as reflected by reduced formation of d5-sphingosine and Cer (d18:1/24:1), respectively (Figures 6E and 6F). Together, these findings demonstrate that MFSD8 loss compromises multiple lysosomal lipid degradation pathways, potentially through disruption of the BMP-dependent membrane environment required for efficient lipid hydrolysis.

To assess whether exogenous BMP could alleviate lysosomal dysfunction *in vivo*, we focused on BMP (22:6/22:6), one of the most depleted BMP species in *Mfsd8*^−/−^ lysosomes. Chiral lipid analysis confirmed that the endogenous species predominantly corresponded to the *S,S*-BMP stereoisomer, based on its retention time relative to authentic *S,S*- and *R,S*-BMP standards (Figure S6A). We therefore administered *S,S*-BMP (22:6/22:6)-containing liposomes (50:50 DOPC:BMP) to *Mfsd8*^−/−^ mice through consecutive intravenous injections, 12 h apart. Six hours after the second injection, liver lysosomes were immunopurified for targeted lipidomics, immunoblotting, and functional assays (Figure 6G). BMP administration replenished lysosomal BMP (22:6/22:6) levels, increased the abundance of PLA2G15 and CLN5, and improved PC and SM hydrolysis (Figures 6H–6J). Together, these findings provide preliminary evidence that exogenous BMP supplementation can alleviate lysosomal lipid catabolic defects associated with MFSD8 loss.

Together, these results demonstrate that MFSD8 loss compromises multiple lysosomal lipid degradation pathways and suggest that replenishing lysosomal BMP, via exogenous supply can alleviate these defects.

### 7. MFSD8 loss reveals distinct circulating and urinary lipid signatures of CLN7 disease

We next investigated whether the disruption of lysosomal LPG and BMP homeostasis was reflected in plasma and urine, potentially providing accessible disease biomarkers. Untargeted plasma lipidomics identified LPG 22:6 as the only significantly elevated lipid species in *Mfsd8*^−/−^ mice, which was independently confirmed by targeted lipidomics (Figures 7A and 7B; Table S9). Plasma GPG levels, however, remained unchanged (Figure 7C). To investigate whether elevated circulating LPG resulted from increased extracellular phospholipid hydrolysis, we assessed the capacity of mouse plasma to generate LPG from exogenous BMP substrates. No apparent differences in LPG formation were observed between genotypes, arguing against increased plasma-mediated BMP hydrolysis as the source of elevated circulating LPG (Figure 7D).

**Figure 7.**
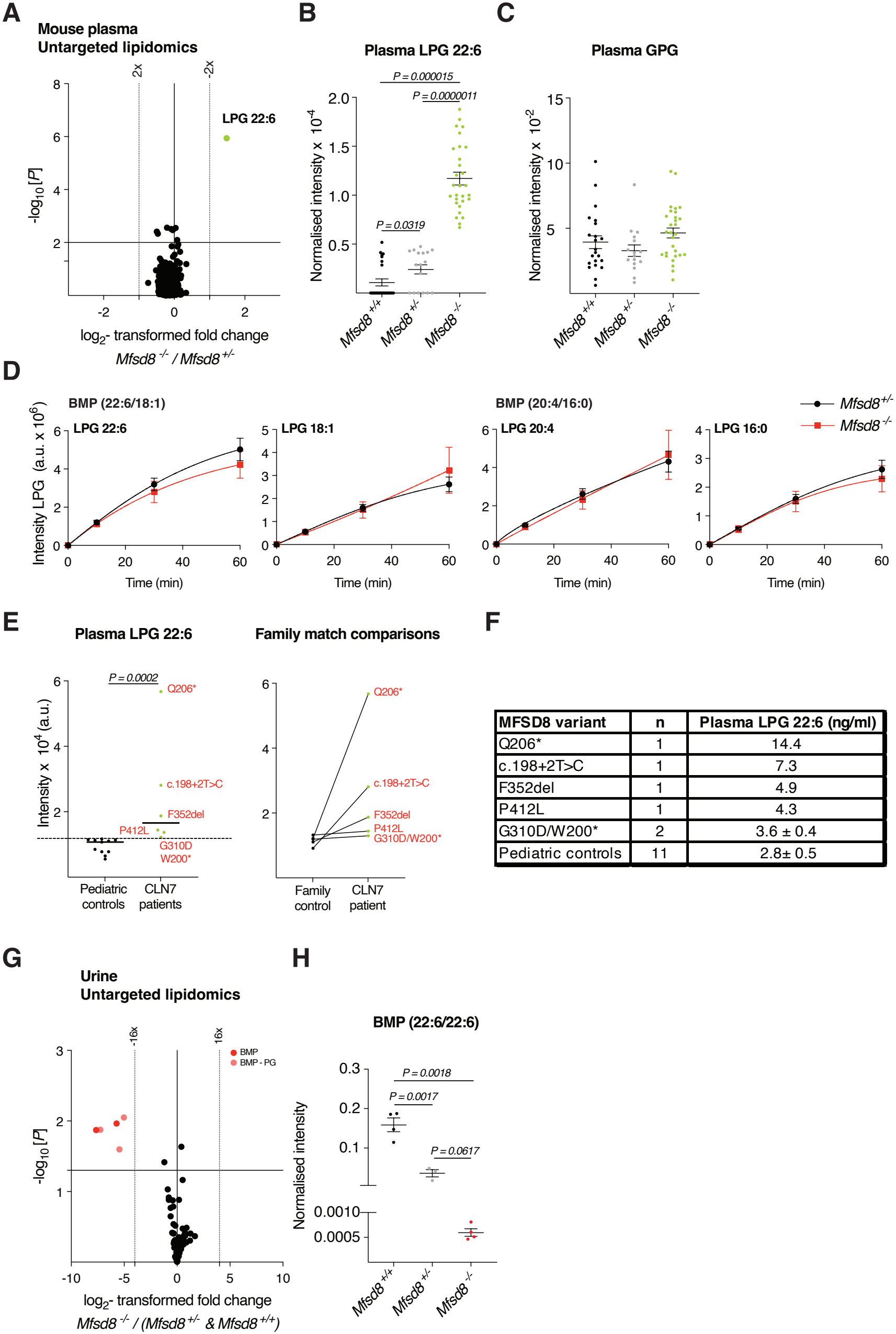
MFSD8 loss reveals distinct plasma and urinary lipid signatures of CLN7 disease. **(A)** Volcano plot showing differential plasma lipid abundance between *Mfsd8*^−/−^ and *Mfsd8*^+/−^ mice determined by untargeted lipidomics. LPG 22:6 is highlighted in green. Dashed vertical lines indicate twofold changes, and the horizontal line indicates *P* = 0.01. **(B)** Plasma LPG 22:6 abundance in *Mfsd8*^+/+^, *Mfsd8*^+/−^, and *Mfsd8*^−/−^ mice. Abundances are expressed as MS signal intensities normalized to the total lipid signal. Each data point represents an individual mouse, with mean ± SEM shown. Statistical significance was determined using an unpaired, two-tailed Student’s *t*-test, with *P* values indicated. **(C)** Plasma glycerophosphoglycerol (GPG) abundance in *Mfsd8*^+/+^, *Mfsd8*^+/−^, and *Mfsd8*^−/−^ mice. Abundances are expressed as MS signal intensities normalized to spiked isotope-labeled amino acid internal standards. Each data point represents an individual mouse, with mean ± SEM shown. Statistical significance was assessed using an unpaired, two-tailed Student’s *t*-test. **(D)** Assessment of plasma phospholipase activity by monitoring the time-dependent formation of LPG species following incubation of mouse plasma with BMP (22:6/18:1) or BMP (20:4/16:0). Formation of LPG 22:6 and LPG 18:1 (left) and LPG 20:4 and LPG 16:0 (right) was monitored by mass spectrometry over 60 min. Abundances are expressed as MS signal intensities. **(E)** Plasma LPG 22:6 abundance in CLN7 patients compared with pediatric controls (left) and unaffected family members (right). Patients carry the *MFSD8* variants p.Q206* (nonsense), c.198+2T>C (splice-site), F352del (in-frame deletion), p.P412L (missense), or G310D/W200* (compound heterozygous missense/nonsense variants). Each variant represents one patient, except G310D/W200*, which represents two affected siblings carrying the same compound heterozygous variants. Lines connect affected patients with their unaffected family controls. Statistical significance between CLN7 patients and pediatric controls was determined using a two-tailed Mann–Whitney U test (*P* = 0.0002). **(F)** Absolute plasma LPG 22:6 concentrations in CLN7 patients stratified by *MFSD8* genotype and in pediatric controls. Concentrations were determined using a standard calibration curve and are expressed in ng/mL. Values are presented as individual measurements for n = 1 and as mean ± SD for n ≥ 2. The number of individuals in each group is indicated by n. **(G)** Volcano plot showing differential urinary lipid abundance in *Mfsd8*^−/−^ mice relative to *Mfsd8*^+/+^ and *Mfsd8*^+/−^ controls. BMP and BMP/PG lipid features are highlighted in red and pink, respectively. Dashed vertical lines indicate 16-fold changes, and the horizontal line indicates *P* = 0.05. **(H)** Urinary BMP (22:6/22:6) abundance in *Mfsd8*^+/+^, *Mfsd8*^+/−^, and *Mfsd8*^−/−^ mice. Abundances are expressed as MS signal intensities normalized to the total lipid signal. Individual data points and mean ± SEM are shown. Statistical significance was determined using an unpaired, two-tailed Student’s *t*-test, with *P* values indicated.

Consistent with our findings in mice, targeted plasma lipidomics revealed significantly elevated LPG 22:6 levels in CLN7 patients compared with age-matched controls (*P* = 0.0002), despite considerable variability within the patient cohort (Figure 7E; Table S10). Notably, patients carrying the nonsense protein-null allele p.Q206* and splice-site c.198+2T>C variants exhibited higher circulating LPG 22:6 levels than those carrying missense variants or compound heterozygous genotypes. Comparisons with unaffected family members showed a similar pattern. Absolute quantification using a standard calibration curve revealed a graded elevation in plasma LPG 22:6 concentrations, ranging from 3.6 to 14.4 ng/mL across patient genotypes, compared with 2.8 ± 0.5 ng/mL in pediatric controls (Figure 7F). These findings suggest that circulating LPG 22:6 levels may reflect the extent of MFSD8 functional impairment establishing a geneotype-phenotype correlation.

Urine lipid profiling further revealed altered BMP excretion, including a significant reduction in BMP (22:6/22:6) (Figures 7G and 7H; Table S11). Together, these findings link disrupted lysosomal LPG and BMP homeostasis to distinct plasma and urinary lipid signatures, highlighting circulating LPG 22:6 as a potential biomarker of residual MFSD8 function.

## DISCUSSION

MFSD8 is a putative major facilitator superfamily (MFS) transporter whose substrate and molecular function remain unknown. Previous studies have linked MFSD8 loss to alterations in autophagy, lysosomal trafficking, size, pH, and ion homeostasis, which may represent secondary consequences rather than its primary molecular function. ^7,31,32^ Here, we identify MFSD8 as a critical determinant of lysosomal LPG availability and BMP biosynthesis. Our findings establish a previously unrecognized step in lysosomal BMP metabolism and provide a mechanistic framework linking several genetically distinct forms of NCL. Recent advances have begun to reveal an unexpected convergence of NCL-associated proteins on BMP metabolism. Rather than functioning independently, several of these proteins appear to participate in a coordinated biosynthetic pathway that spans the ER and lysosomes. The stereochemically appropriate *S, S*-GPG precursor is acylated by CLN8 at the ER to produce *S, S*-LPG, whereas the final conversion of LPG to BMP is mediated by the lysosomal enzyme CLN5. ^9,10^ This spatial separation raises a fundamental question: how does ER-derived LPG reach the lysosomal compartment where BMP synthesis occurs? Our findings place MFSD8 at this previously unresolved step, providing a tangible potential link between precursor generation in the ER and BMP synthesis in lysosomes. This model extends the emerging BMP biosynthetic pathway to include a membrane transport step. Thus, loss of any of these three proteins disrupts BMP biosynthesis and depletes lysosomal BMP, as demonstrated in this study for MFSD8 and in previous studies for CLN8 and CLN5. This shared metabolic defect may represent a common pathogenic mechanism underlying the overlapping clinical and neuropathological features of genetically distinct NCL disorders. Our findings support a direct role for MFSD8 in lysosomal LPG import. Importantly, isolated lysosome assays demonstrated MFSD8-dependent LPG uptake and subsequent conversion to BMP, providing evidence for a transport function independent of intracellular trafficking. This interpretation is further supported by the contrasting distribution of LPG 18:1 in MFSD8-KO cells, where lysosomal levels were markedly reduced despite elevated whole-cell abundance. Re-expression of WT MFSD8 restored lysosomal LPG and reduced cellular LPG levels, whereas the disease-associated p.T294K variant failed to rescue either phenotype. Together, these results indicate that lysosomal LPG depletion primarily reflects impaired import rather than reduced cellular LPG availability or production.

Interestingly, a similar pattern emerged *in vivo*, with contrasting LPG levels in lysosomes and plasma. *Mfsd8*^−/−^ mouse lysosomes exhibited marked depletion of LPG species, particularly LPG 22:6, without a corresponding increase in whole-tissue levels. Instead, plasma LPG 22:6 was elevated in *Mfsd8*^−/−^ mice. In patients, however, this increase varied across pathogenic *MFSD8* variants, with higher circulating LPG levels observed in individuals carrying severe truncating or splice-site variants than in those with missense or in-frame variants. This variability may reflect the genetic heterogeneity of CLN7 disease, for which more than 50 pathogenic *MFSD8* variants have been reported, and differences in residual MFSD8 function. ^5^ The association between more severe MFSD8 dysfunction and higher circulating LPG levels raises the possibility that impaired lysosomal LPG delivery promotes its extracellular release, potentially explaining the absence of increased tissue LPG. Our plasma phospholipase assays revealed no significant increase in BMP hydrolysis in *Mfsd8*^−/−^ mice compared with *Mfsd8*^+/−^ controls, arguing against enhanced plasma BMP degradation as the source of elevated circulating LPG. These findings favor increased cellular release or reduced clearance as a potential explanation for elevated circulating LPG, although this possibility remains to be experimentally established. Although our findings support a role for MFSD8 in lysosomal LPG availability, its precise transport mechanism remains unresolved. MFS proteins employ diverse mechanisms, including facilitated diffusion and ion-coupled symport or antiport. ^6^ Previous reports of chloride-associated activity for MFSD8 raise the possibility that LPG translocation is coupled to chloride movement across the lysosomal membrane. ^7^ However, direct MFSD8-mediated LPG transport remains to be established using purified MFSD8 reconstituted into proteoliposomes. Interestingly, extracellular LPG was efficiently taken up by cells, suggesting an additional import mechanism at the plasma membrane. Of particular interest is MFSD2A, another member of the MFS family that mediates sodium-dependent LPC transport across the plasma membrane and whose deficiency causes severe neurodevelopmental disorders, including progressive microcephaly. Although MFSD2A has not been established as an LPG transporter, its ability to recognize and transport lysophospholipids illustrates a potential mechanism through which structurally related lipids can cross cellular membranes. ^33,34^ Whether LPG uptake involves a similar process, and how extracellularly acquired LPG is subsequently delivered to MFSD8-containing lysosomal membranes, remain important questions for future investigation.

An additional consideration is the stereochemical specificity of LPG recognition. The biosynthetic pathway involving CLN8 and CLN5 suggests that *S,S*-LPG is the physiologically relevant precursor for BMP synthesis. However, our cell-based uptake experiments employed *R,S*-LPG, which was nevertheless delivered to lysosomes and incorporated into BMP. This raises the possibility that exogenous LPG undergoes stereochemical conversion before entering the lysosomal biosynthetic pathway, potentially through an unidentified epimerization mechanism. Alternatively, LPG may be processed through additional pathways or exhibit greater stereochemical flexibility than currently appreciated. Interestingly, the effects of MFSD8 loss on labeled LPG uptake and conversion to BMP were more pronounced in cell-based assays than in isolated lysosomes, suggesting that efficient lysosomal LPG delivery may depend on additional cellular factors that are partially lost during lysosomal isolation. These could include lipid-binding proteins, membrane contact sites, accessory transport proteins, or mechanisms that maintain the appropriate membrane environment.

BMP supports lysosomal lipid degradation by facilitating intraluminal membrane organization and lipid hydrolysis. ^17,18,35^ Consistent with this role, MFSD8 loss altered the abundance of several lysosomal lipid-metabolizing enzymes and impaired PC, SM, GlcCer, and GM1 degradation. These defects may partly result from BMP depletion, as *in vivo* supplementation with *S,S*-BMP (22:6/22:6) restored lysosomal BMP levels in *Mfsd8*^−/−^ mice, accompanied by increased PLA2G15 and CLN5 abundance and improved PC and SM hydrolysis. Consistent with these findings, supplementation with *S,S*-BMP (18:1/18:1) has been reported to alleviate phospholipid storage in CLN8-deficient cells. Together, these findings suggest that replenishing lysosomal BMP may alleviate lipid degradation defects across distinct forms of Batten disease. ^36^

Beyond its mechanistic implications, elevated plasma LPG 22:6 in patients carrying more disruptive *MFSD8* variants suggests its potential as a biomarker of disease severity and prognosis, pending further validation, therapeutic response, particularly to interventions restoring MFSD8 function or BMP homeostasis. However, larger patient cohorts, longitudinal studies, and comparisons with other lysosomal disorders are needed to establish its diagnostic specificity and clinical utility.

In summary, our study identifies MFSD8 as a key mediator of lysosomal LPG uptake for BMP biosynthesis. By positioning MFSD8 between the ER-associated protein CLN8 and the lysosomal enzyme CLN5, our findings establish an interorganelle metabolic pathway that provides a biochemical framework for understanding the convergence of genetically distinct forms of NCL. Future studies will be needed to resolve the precise transport mechanism, substrate stereochemical specificity, and potential involvement of accessory factors.

## SUPPLEMENTARY FIGURES

**Figure S1.**
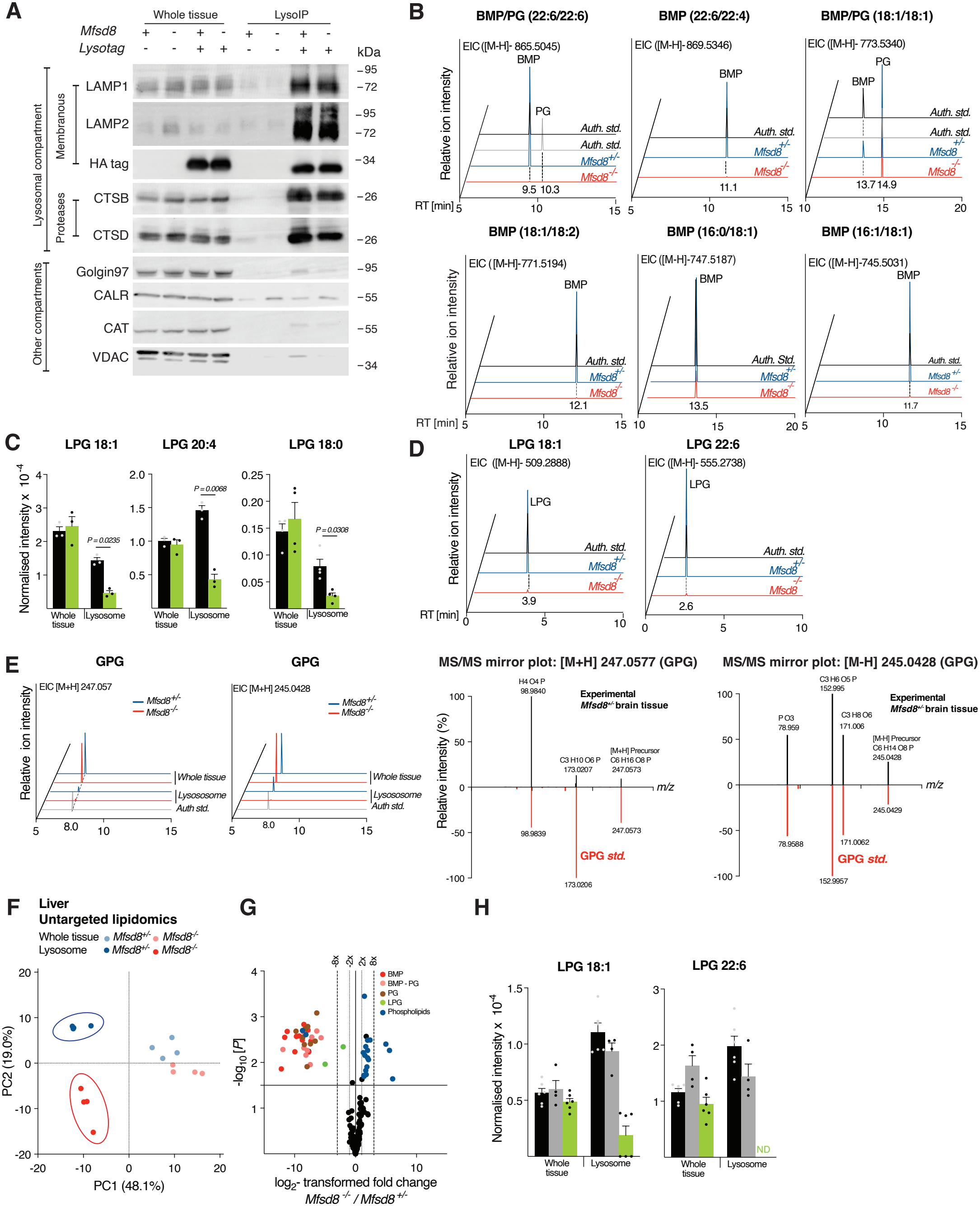
Validation of lysosomal isolation and lipidomic alterations in *Mfsd8*-deficient mice. **(A)** Immunoblot analysis of lysosomal markers (LAMP1, LAMP2, TMEM192-3×HA, CTSB, and CTSD) and nonlysosomal organelle markers (GOLGIN97, CALR, CAT, and VDAC) in whole-brain tissue and immunopurified lysosomes from *Mfsd8*^+/−^ and *Mfsd8*^−/−^ mice, demonstrating comparable lysosomal enrichment between genotypes with minimal contamination from nonlysosomal organelles. Immunoblots are representative of three independent experiments. **(B)** Representative extracted ion chromatograms (EICs) of BMP species in brain lysosomal extracts, demonstrating chromatographic separation and matching retention times (RT) with authentic standards (*auth. std.*), supporting their identification. **(C)** Relative abundance of selected LPG species (18:0, 18:1, and 20:4) in whole-brain tissue and immunopurified lysosomes from control and *Mfsd8*^−/−^ mice. Data are representative of two independent experiments. **(D)** Representative EICs of LPG 18:1 and LPG 22:6 in brain lysosomal extracts. **(E)** Representative EICs and tandem mass spectrometry (MS/MS) mirror plots supporting the identification of GPG in brain tissue and lysosomal fractions using authentic standards. **(F)** PCA of untargeted lipidomic profiles from whole-liver tissue and immunopurified lysosomes of control *Mfsd8*^+/−^ and *Mfsd8*^−/−^ male mice, aged 11-13 weeks. **(G)** Volcano plot showing differential lipid abundance in liver lysosomes from *Mfsd8*^−/−^ male mice relative to controls, highlighting selected lipid classes. **(H)** Abundance of LPG 18:1 and LPG 22:6 in whole-liver tissue and immunopurified lysosomes from *Mfsd8*^+/+^, *Mfsd8*^+/−^, and *Mfsd8*^−/−^ male mice, aged 11-13 weeks. Data are presented as mean ± SEM; *n* = 6 biologically independent *Mfsd8*^+/+^ mice, *n* = 4 *Mfsd8*^+/−^ mice, and *n* = 6 *Mfsd8*^−/−^ mice. Statistical significance was determined using a two-tailed unpaired Student’s *t*-test. Data are representative of three independent experiments. ND, not detected.

**Figure S2.**
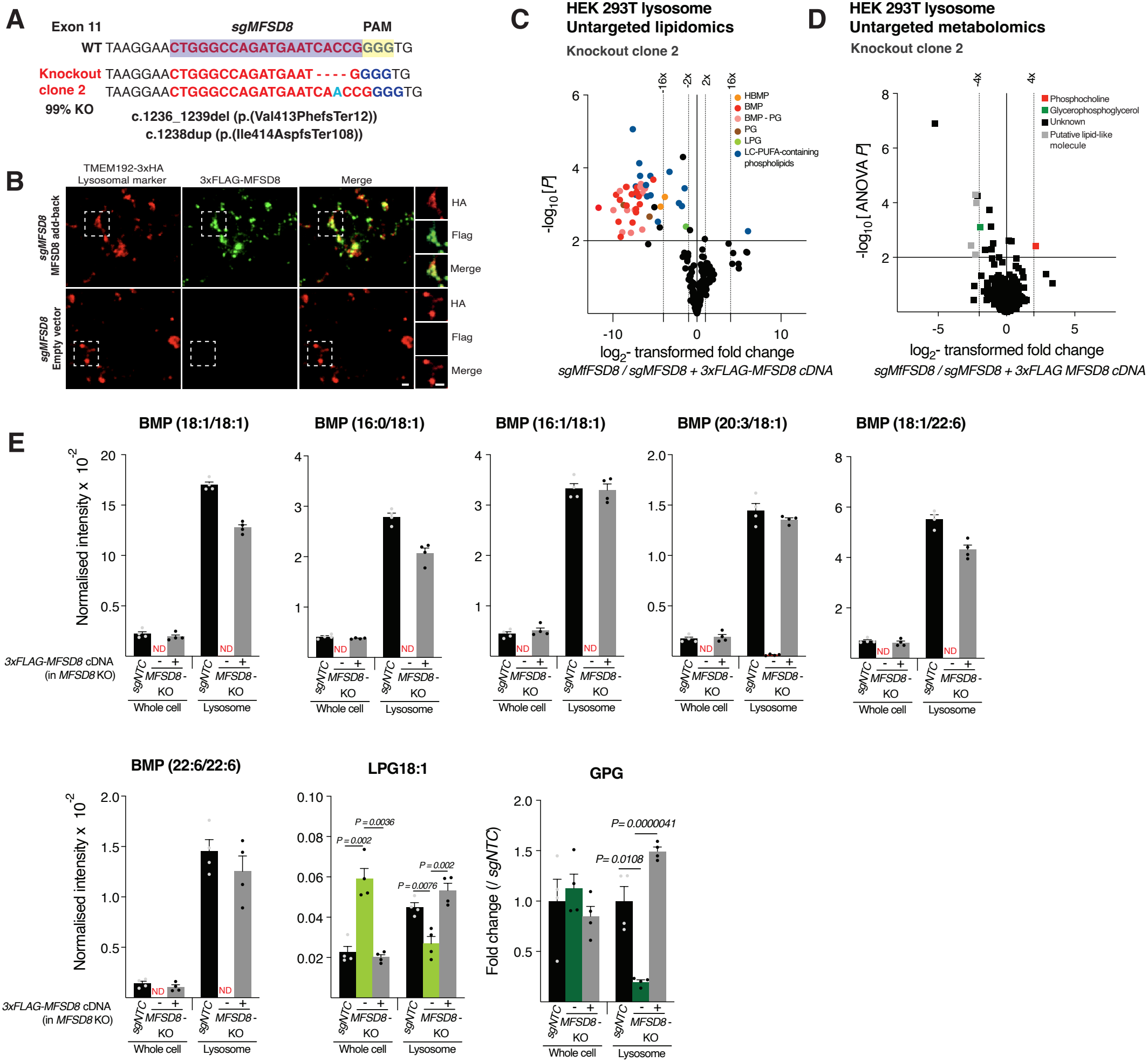
An independent MFSD8 knockout clone confirms disruption of lysosomal BMP and LPG homeostasis. **(A)** CRISPR–Cas9-mediated disruption of *MFSD8* in an independent HEK293T knockout clone (clone 2). Schematic showing the sgRNA target sequence in exon 11 and the two identified mutations, c.1236_1239del and c.1238dup, resulting in frameshift disruptions of *MFSD8*. **(B)** Immunofluorescence analysis confirming lysosomal localization of re-expressed 3×FLAG-MFSD8 in MFSD8-KO HEK293T cells (clone 2), detected using anti-FLAG and anti-HA (TMEM192-3×HA) antibodies. Insets show magnified regions. Scale bars, 5 µm; enlarged insets, 2 µm. Images are representative of three independent experiments. **(C)** Volcano plot showing differential abundance of lipidomic features in immunopurified lysosomes from MFSD8-KO HEK293T cells (clone 2) relative to cells re-expressing 3×FLAG-MFSD8. Selected lipid classes are highlighted as described in Figure 2C. **(D)** Volcano plot showing differential abundance of polar metabolomic features in immunopurified lysosomes from MFSD8-KO HEK293T cells (clone 2) relative to cells re-expressing 3×FLAG-MFSD8. GPG is highlighted in green. **(E)** Abundance of BMP (18:1/18:1), LPG 18:1, and GPG in whole-cell extracts and immunopurified lysosomes from MFSD8-KO HEK293T cells (clone 2), with or without 3×FLAG MFSD8 re-expression. Lipid abundance is expressed as normalized intensity, whereas GPG abundance is expressed as fold change relative to the corresponding s*gNTC* control. Data are presented as mean ± SEM. ND, not detected.

**Figure S4.**
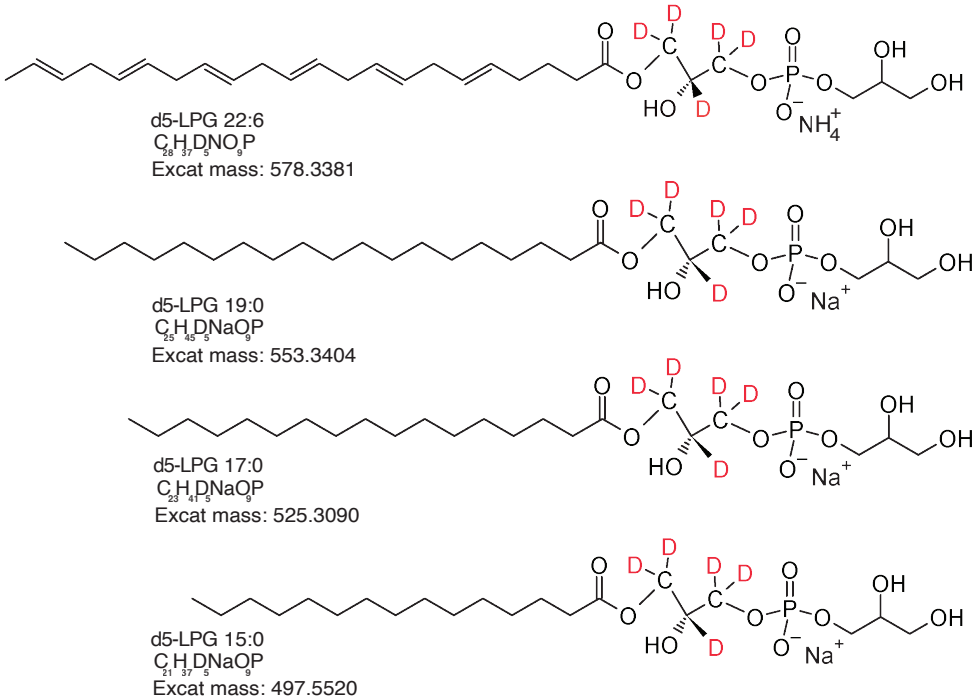
Chemical structures of deuterium-labeled LPG (d5-LPG) species used in the uptake assays, including d5-LPG 22:6, 19:0, 17:0, and 15:0. Deuterium-labeled positions are highlighted in red, and the corresponding molecular formulas and exact masses are indicated.

**Figure S5.**
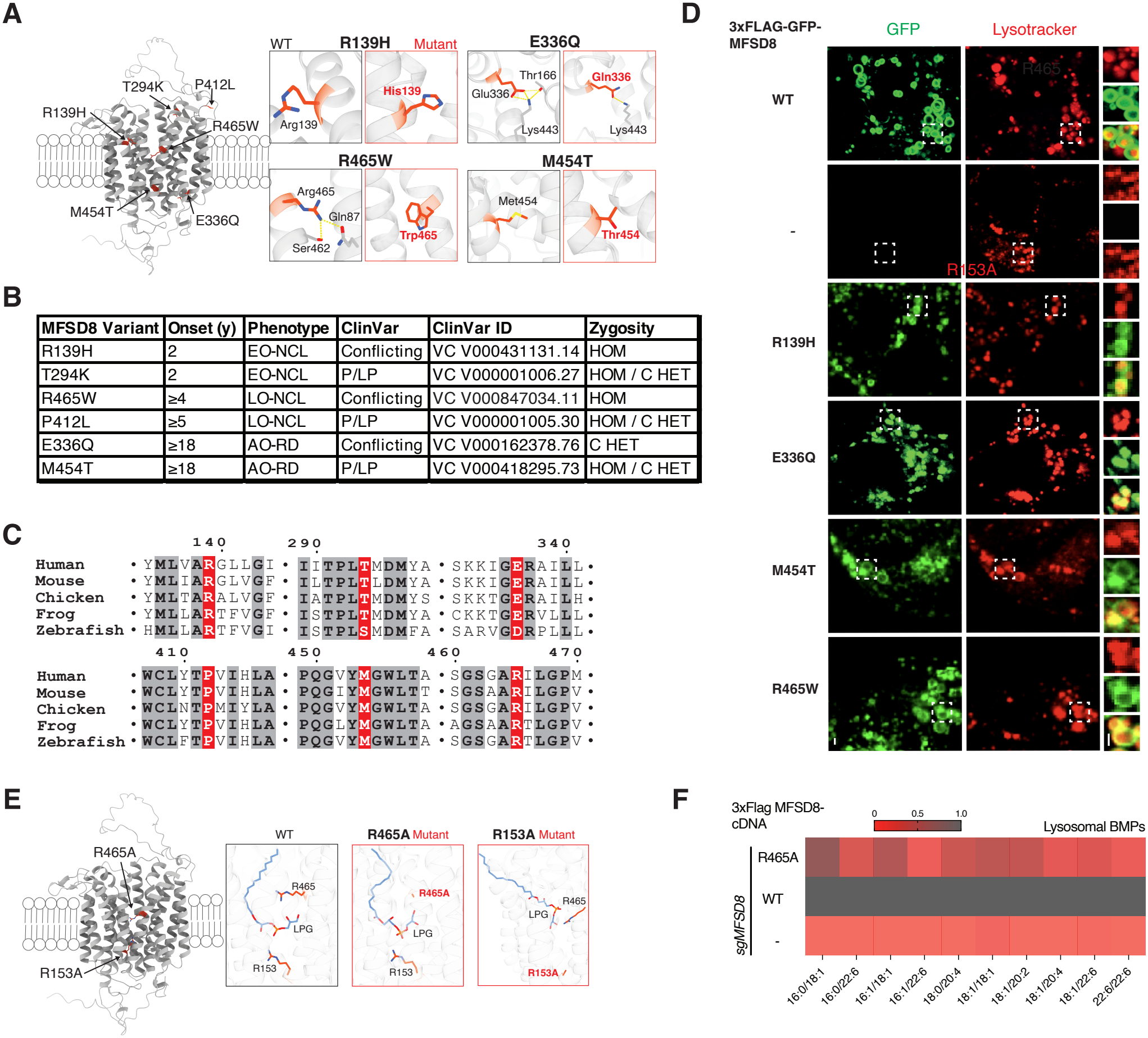
Structural modeling, clinical classification, sequence conservation, and lysosomal localization of disease-associated MFSD8 variants. **(A)** AlphaFold 3-predicted structural model of human MFSD8 highlighting the locations of disease-associated variants p.R139H, p.T294K, p.E336Q, p.P412L, p.M454T, and R465W. Enlarged views compare the positions and neighboring residues of R139H, p.E336Q, R465W, and p.M454T in wild-type (WT) and mutant MFSD8, highlighting predicted changes in local residue interactions. **(B)** Clinical characteristics of disease-associated MFSD8 variants, including age of onset, disease phenotype, ClinVar classification, and ClinVar accession numbers. EO, early onset; LO, late onset; AO, adult onset; NCL, neuronal ceroid lipofuscinosis; RD, retinal dystrophy; P/LP, pathogenic/likely pathogenic. **(C)** Multiple sequence alignment of MFSD8 orthologs from human, mouse, chicken, frog, and zebrafish, highlighting the conservation of residues corresponding to disease-associated MFSD8 variants across species. **(D)** Representative live-cell fluorescence images of MFSD8-KO HEK293T cells expressing GFP-tagged WT MFSD8 or the p.R139H, p.E336Q, p.M454T, and p.R465W variants, alongside MFSD8-KO cells without re-expression. Lysosomes were labeled with LysoTracker Red, and GFP fluorescence was used to visualize MFSD8 localization. Enlarged views of the indicated regions are shown below each image. Scale bars, 5 µm; enlarged insets, 2 µm. **(E)** AlphaFold 3-predicted structural models of WT MFSD8 and the R153A, R465A, and R153A/R465A mutants, highlighting predicted changes in local residue interactions involving the conserved residues R153 and R465. **(F)** Heatmap showing relative lysosomal BMP levels in MFSD8-KO HEK293T cells expressing WT 3×FLAG MFSD8 or the R465A mutant. BMP abundances were expressed as fold changes relative to WT MFSD8-rescued cells, which were set to 1 for each BMP species. The color scale represents relative BMP abundance, with species arranged according to their fatty acyl compositions.

**Figure S6.**
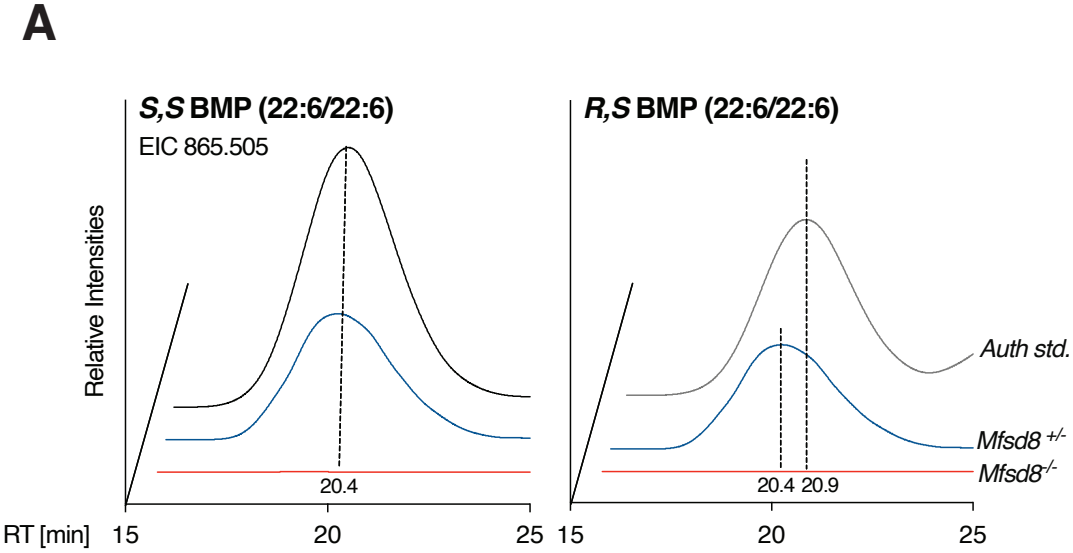
Stereochemical characterization of lysosomal BMP. **(A)** Extracted ion chromatograms (EIC, m/z 865.505) of BMP (22:6/22:6) from immunopurified lysosomes of *Mfsd8*^+/−^ and *Mfsd8*^−/−^ mice, compared with authentic *S,S*-BMP (left) and *R,S*-BMP (right) standards. Dashed vertical lines indicate the retention times of the endogenous BMP species (20.4 min) and the authentic stereoisomer standards (20.4 and 20.9 min for *S,S*- and *R,S*-BMP, respectively).

## SUPPLEMENTARY TABLES

**Table S1: Untargeted lipidomic analysis of brain lysosomes from *Mfsd8*^+/−^ and *Mfsd8*^−/−^ mice.** Untargeted lipidomic profiling was performed on immunopurified brain lysosomes from *Mfsd8*^+/−^; LysoTag+ and *Mfsd8*^−/−^; LysoTag+ mice. Lipid abundances were background-corrected using signals detected in LysoTag− controls. Statistical significance was determined using a two-tailed unpaired Student’s *t*-test on log_10_-transformed values. The data shown were obtained from four male mice per genotype, with age of 11-13 weeks for *Mfsd8*^+/−^ and *Mfsd8*^−/−^ mice, respectively. Experiments were independently performed three times. Related to Figure. 1B

**Table S2: Untargeted metabolomic analysis of brain lysosomes from *Mfsd8*^+/−^; LysoTag+ and *Mfsd8*^−/−^; LysoTag+ mice.** Statistical significance was determined using a two-tailed unpaired Student’s *t*-test on log_10_-transformed values (*n* = 3 mice per genotype). The mice were male, aged 10-13 weeks and the experiment was independently performed three times. Related to Figure. 1D

**Table S3: Untargeted lipidomic analysis of liver lysosomes from *Mfsd8*^+/−^ and *Mfsd8*^−/−^ mice.** Lipidomic profiling and statistical analyses were performed as described for Table S1. The data shown were obtained from four male mice per genotype, with age of 11-13 months, respectively. The experiment was independently performed three times using mice of different ages and sexes. Related to Figure. S1G

**Table S4: Untargeted lipidomic analysis of lysosomes from *MFSD8*-KO HEK293T cells (clone 1), with or without re-expression of 3×FLAG-MFSD8.** Untargeted lipidomic profiling was performed on immunopurified lysosomes from *sgMFSD8* (KO) and *sgMFSD8* + 3×FLAG-MFSD8 cDNA cells. Lipid abundances were background-corrected using signals detected in negative-control immunopurifications. Statistical significance was determined using a two-tailed unpaired Student’s *t*-test on log10-transformed values (*n* = 4 replicates per condition). The experiment was independently performed three times. Related to Figure. 2C

**Table S5. Untargeted metabolomic analysis of lysosomes from *MFSD8*-KO HEK293T cells (clone 1), with or without re-expression of 3×FLAG-MFSD8.** Untargeted metabolomic profiling was performed on immunopurified lysosomes from *sgMFSD8* (KO) and *sgMFSD8* + 3×FLAG-MFSD8 cDNA cells. Statistical significance was determined using a two-tailed unpaired Student’s *t*-test on log10-transformed values (*n* = 3 replicates per condition). The experiment was independently performed three times. Related to Figure. 2D

**Table S6. Untargeted lipidomic analysis of lysosomes from *MFSD8*-KO HEK293T cells (clone 2), with or without re-expression of 3×FLAG-MFSD8.** Lipidomic profiling, background correction, and statistical analyses were performed as described for clone 1 (*n* = 4 replicates per condition). The experiment was independently performed three times. Related to Figure. S2C

**Table S7. Untargeted metabolomic analysis of lysosomes from *MFSD8*-KO HEK293T cells (clone 2), with or without re-expression of 3×FLAG-MFSD8.** Metabolomic profiling and statistical analyses were performed as described for clone 1 (*n* = 3 replicates per condition). The experiment was independently performed three times. Related to Figure. S2D

**Table S8. Proteomic analysis of brain lysosomes from *Mfsd8*^+/−^ and *Mfsd8*^−/−^ mice.** Proteomic profiling was performed on immunopurified brain lysosomes from female mice aged 12-15 weeks (*n* = 4 mice per genotype). Protein abundances were background-corrected using the corresponding mock-IP controls to remove nonspecific signals. Log_2_ fold changes represent the average log2 abundance ratio between *Mfsd8*^−/−^ and *Mfsd8*^+/−^ lysosomal samples, calculated from background-corrected values. Statistical significance was determined using a two-tailed unpaired Student’s *t*-test. Related to Figure. 6A

**Table S9. Untargeted lipidomic analysis of plasma from *Mfsd8*^+/+^, *Mfsd8*^+/−^, and *Mfsd8*^−/−^ mice.** Untargeted lipidomic profiling was performed on plasma samples from male and female mice aged 11–36 weeks (*n* = 71 mice in total; 40 females and 31 males). Related to Figure. 7A

**Table S10. Clinical and genetic characteristics of human study participants.** Demographic information, including age and sex, clinical classification, and *MFSD8* genotype of individuals providing plasma samples. Participants include patients with *MFSD8*-associated disease, heterozygous carriers, and unaffected controls. All samples were de-identified and assigned unique study codes. Related to Figure. 7E-F

**Table S11. Untargeted lipidomic analysis of urine from *Mfsd8*^+/+^, *Mfsd8*^+/−^, and *Mfsd8*^−/−^ mice.** Untargeted lipidomic profiling was performed on urine samples from female mice aged 9– 20 weeks (*n* = 11 mice in total). Related to Figure. 7G

## ACKNOWLEDGEMENTS

This research was supported by King Abdullah University of Science and Technology (KAUST) through core funding BAS/1/1116-01-08 and Competitive Research Grant CRG2024 URF/1/6455-01-01 (both to N.N.L.). We thank past and present members of the Laqtom laboratory for their valuable scientific discussions and assistance, as well as the staff of the KAUST Core Labs for their expertise and support throughout this study. We thank Yu Zhang for generating a subset of the mutant plasmids and engineered tagged cell lines used in this study.

We also acknowledge the Institutional Review Boards (IRBs) of KAUST (Protocol No. 23IBEC059) and King Fahad Medical City (KFMC; IRB No. 25-331) for facilitating this collaborative research.

## MATERIALS

### Reagents, lipid substrates and standards, antibodies, and plasmids

The following tables below provide details on the materials used in this study, including their resources and relevant specifications. Experimental applications and procedures are described in the corresponding Methods sections.

#### 1. Reagents

| **Reagent** | **Supplier** | **Catalog number** |
|---|---|---|
| Pierce ECL Plus Western Blotting Substrate | Thermo Fisher Scientific | 32132 |
| Sera-Mag SpeedBeads™ Carboxylate-Modified Magnetic Particles (Hydrophilic) | Cytiva | 45152105050250 |
| Sera-Mag SpeedBeads™ Carboxylate-Modified Magnetic Particles (Hydrophobic) | Cytiva | 65152105050250 |
| Pierce anti-HA magnetic beads | Thermo Scientific | 88837 |
| Tris(2-carboxyethyl)phosphine hydrochloride | Sigma-Aldrich | C4706 |
| 2-Iodoacetamide | Thermo Scientific | A14715.14 |
| Triethylammonium bicarbonate buffer | Sigma-Aldrich | T7408 |
| Sequencing Grade Modified Trypsin | Promega | V5111 |
| LysoTracker Red DND-99 | Invitrogen | L7528 |
| Fatty acid-free BSA | Sigma-Aldrich | A8806-5G |
| Fibronectin | Sigma-Aldrich | CLS356008 |
| Polybrene | Sigma-Aldrich | TR-1003-G |
| Polyethylenimine (PEI) | Polysciences | 23966 |
| Protease inhibitor cocktail | Sigma-Aldrich | 1183617001 |
| Paraformaldehyde 16% Solution, EM grade | Electron Microscopy Sciences | 15710 |
| DAPI Fluoromount-G | Southern Biotech | 0100-20 |
| TRITON™ X-100 (Polyethylene glycol tert-octylphenyl ether) | VWR Life Sciences | M143-1L |
| Normal goat serum | Thermo Fisher Scientific | PCN5000 |
| QuickExtract DNA Extraction Solution | Thermo Fisher Scientific | 17905372 |
| GoTaq DNA Polymerase | Promega | M7123 |
| Phusion Green Hot Start II High-Fidelity PCR Master Mix | Thermo Fisher Scientific | F566L |
| Chemically competent E. coli DH5alpha | Thermo Fisher Scientific | 18258012 |
| Novex WedgeWell Tris-Glycine Mini Gels, 4-20% | Invitrogen | XP04205BOX |
| Pierce BCA Protein Assay | Thermo Fisher Scientific | 23225 |

#### 2. Lipid substrates and standards

| **Lipids** | **Supplier** | **Catalog number** |
|---|---|---|
| LPG 22:6 | Avanti Polar Lipids | Custom |
| LPG 22:6-d5 | Avanti Polar Lipids | Custom |
| LPG 18:1 | Avanti Polar Lipids | A85070 |
| LPG 15:0-d5 | Avanti Polar Lipids | A85123 |
| LPG 17:0-d5 | Avanti Polar Lipids | A85072 |
| LPG 19:0-d5 | Avanti Polar Lipids | A858129 |
| PG 22:6/22:6 | Avanti Polar Lipids | A84492 |
| PG 18:1/ 18:1 | Avanti Polar Lipids | A84475 |
| PG 16:0/18:1 | Avanti Polar Lipids | A84457 |
| PG 18:2/18:2 | Avanti Polar Lipids | Custom |
| PG 16:0/22:6 | Avanti Polar Lipids | Custom |
| BMP 22:6/22:6 R,S | Avanti Polar Lipids | 793093 |
| BMP 22:6/22:6 S,S | Avanti Polar Lipids | 793096 |
| BMP 18:2/22:6 | Avanti Polar Lipids | Custom |
| BMP 20:4/22:6 | Avanti Polar Lipids | Custom |
| BMP 22:4/22:6 | Avanti Polar Lipids | Custom |
| BMP 18:1/18:1 S,S | Avanti Polar Lipids | A85077 |
| BMP 16:0/18:1 | Avanti Polar Lipids | Custom |
| BMP 18:2/20:4 | Avanti Polar Lipids | Custom |
| BMP 18:2/18:2 | Avanti Polar Lipids | Custom |
| BMP 18:1/22:6 | Avanti Polar Lipids | Custom |
| BMP 18:1/22:4 | Avanti Polar Lipids | Custom |
| BMP 18:1/20:4 | Avanti Polar Lipids | Custom |
| BMP 18:1/18:2 | Avanti Polar Lipids | Custom |
| BMP 22:5/22:6 | Avanti Polar Lipids | Custom |
| BMP 16:1/18:1 | Avanti Polar Lipids | Custom |
| BMP 16:0/22:6 | Avanti Polar Lipids | Custom |
| BMP 16:0/20:4 | Avanti Polar Lipids | Custom |
| LPC-d7 18:1 | Avanti Polar Lipids | A89643 |
| c18 glucosyl(B) Ceramide-d5 | Avanti Polar Lipids | A86638 |
| PC-d9 16:0/22:6 | Avanti Polar Lipids | A85809 |
| SM (d18:1/15:0)-d9 | Avanti Polar Lipids | A86686 |
| C24:1 GM1 Ceramide (d18:1/24:1) | Avanti Polar Lipids | A86142 |
| SPLASH Lipidomix | Avanti Polar Lipids | 330707-1EA |
| Metabolomics Amino Acid Mix Standard | Cambridge Isotope Laboratories | MSK-A2-1.2 |
| MSMLS (Mass Spectrometry Metabolite Library) | Sigma-Aldrich | MSMLS lot no. 230-16 |

#### 3. Antibodies

| **Antibody** | **Dilution** | **Supplier** | **Catalog number** |
|---|---|---|---|
| LAMP1 | 1:1,000 (WB) | Cell Signaling Technology | 3243S |
| LAMP2 | 1:1,000 (WB) | DSHB | ABL93S |
| Cathepsin B | 1:1,000 (WB) | Cell Signaling Technology | 31718S |
| Cathepsin D | 1:1,000 (WB) | Cell Signaling Technology | 88239S |
| CLN5 | 1:1,000 (WB) | Abcam | AB170899 |
| PLA2G15 | 1:1,000 (WB) | ProteinTech | 10863-2-AP |
| Golgin 97 | 1:500 (WB) | Cell Signaling Technology | 13192S |
| Calreticulin | 1:3,000 (WB) | Cell Signaling Technology | 12238S |
| Catalase | 1:3,000 (WB) | Cell Signaling Technology | 14097S |
| vDAC | 1:3,000 (WB) | Cell Signaling Technology | 4661S |
| HA | 1:1,000 (WB) | Cell Signaling Technology | 3724S |
| MFSD8 | 1:500 (WB) | Abcam | AB254816 |
| FLAG | 1:1,000 (WB) | Cell Signaling Technology | 8146S |
| GAPDH | 1:1,000 (WB) | Cell Signaling Technology | 5174S |
| HRP-conjugated anti mouse IgG | 1:3,000 (WB) | Cell Signaling Technology | 7076P2 |
| HRP-conjugated anti rabbit IgG | 1:4,000 (WB) | Cell Signaling Technology | 7074P2 |
| Mouse anti-HA | 1:100 (IF) | Cell Signaling Technology | 2367S |
| Rabbit anti-FLAG | 1:200 (IF) | Cell Signaling Technology | 14793S |
| Alexa Fluor 488-conjugated anti-rabbit IgG F(ab′)□ | 1:400 (IF) | Cell Signaling Technology | 4410S |
| Alexa Fluor 647-conjugated anti-mouse IgG F(ab′)□ | 1:400 (IF) | Cell Signaling Technology | 4412S |
| ASAH1 | 1:1000 (WB) | ProteinTech | 11274-1-AP |

#### 4. Plasmids and constructs

Wild-type (WT) MFSD8 was amplified by PCR using cDNA derived from HEK293 cells. Disease-associated MFSD8 variants were generated by site-directed mutagenesis using the WT MFSD8 construct as a template. WT and variant MFSD8 sequences were cloned into lentiviral or retroviral expression vectors to establish stable cell lines for rescue experiments.

The plasmids used in this study are listed below.

| **Plasmid** | **Source** |
|---|---|
| pCDH-puro **(**derived from pCDH-puro-cMyc) | Addgene #46970 |
| pMXs-3×FLAG-Blast (derived from pMXs_Flag-SFXN1) | Addgene #110634 |
| pLJC5-Tmem192-3×HA | Addgene #102930 |
| pLJC6-Tmem192-3×HA | Addgene #104435 |
| pSpCas9(BB)-2A-GFP (PX458) | Addgene #48138 |
| pCMV-VSV-G | Addgene #8454 |
| pCMV-dR8.2 dvpr | Addgene #8455 |
| gag/pol | Addgene #14887 |

#### 5. Guide RNAs and site directed mutagenesis primers

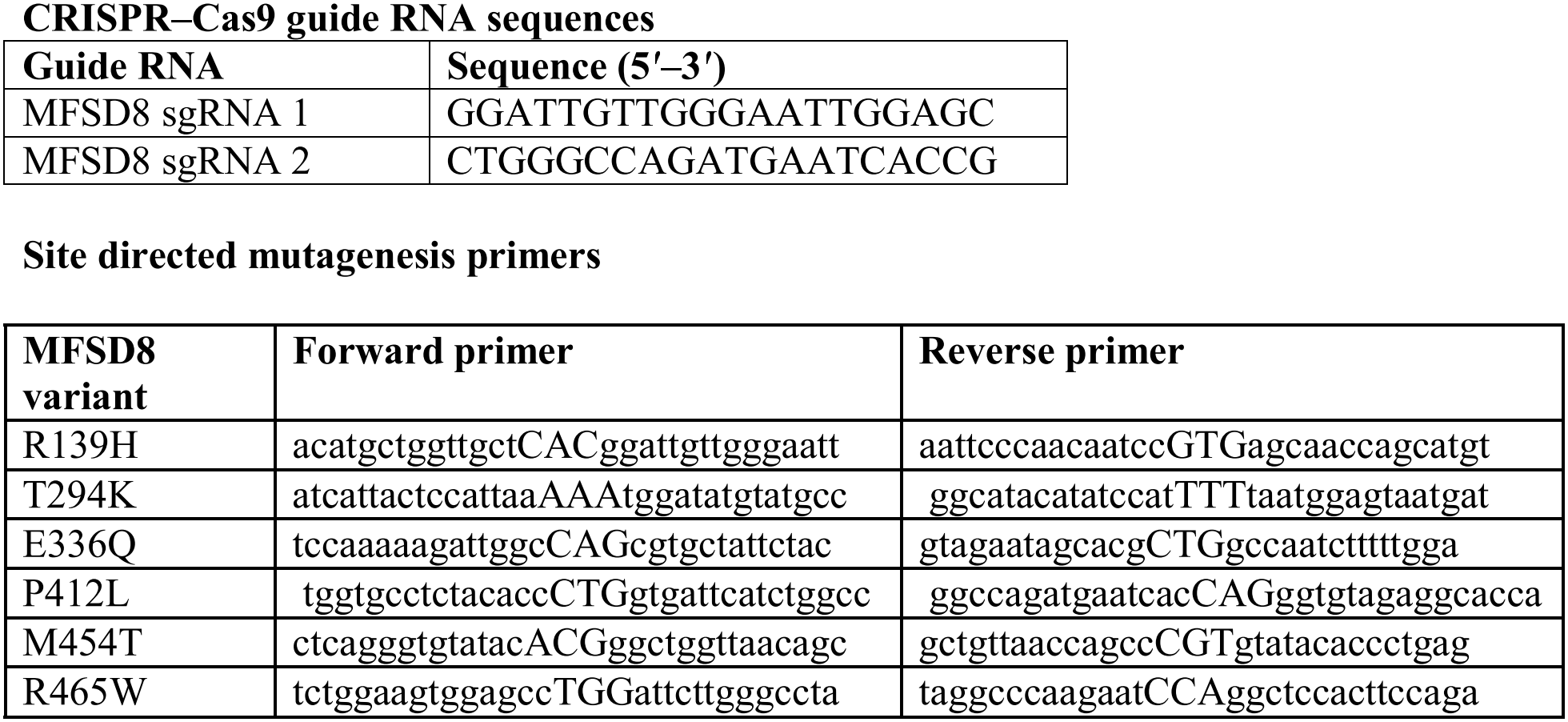

#### 6. Experimental models: cell lines

| **Cell line** | **Source** |
|---|---|
| HEK293T | ATCC |
| HEK293T non-targeting control (NTC) and MFSD8-KO clones (1–2) | In-house |
| HEK293T WT and MFSD8-KO clones (1–2) expressing TMEM192-3xHA, with or without 3×FLAG-MFSD8 rescue | In-house |
| MFSD8-KO HEK293T cells expressing WT or disease-associated MFSD8 variants (R139H, T294K, E336Q, P412L, M454T and R465W), with the indicated epitope or fluorescent tags | In-house |

#### 7. Software and algorithms

- **MetaboScape, version 2025b (15.0.1):** Bruker Daltonics.
- **Compass DataAnalysis, version 6.2:** Bruker Daltonics.
- **Compound Discoverer, version 3.4:** Thermo Fisher Scientific.
- **TraceFinder, version 5.2 SP3:** Thermo Fisher Scientific.
- **GraphPad Prism, version 11.1.0:** GraphPad Software.
- **Fiji (ImageJ), version 1.54.**^11^
- **ICE (Inference of CRISPR Edits), version 4.3.**^12^
- **AlphaFold 3.^7^**
- **Adobe Illustrator, version 31.0:** Adobe Inc.
- **ChemDraw:** RevittySignals

## METHODS

### Mouse studies

Mice were housed under a 12-h light/12-h dark cycle with ad libitum access to food and water in a temperature-controlled (22 °C) and humidity-controlled (∼50%) facility. Animals were maintained under specific pathogen-free conditions, and cages were changed every 4–5 days. *Mfsd8* knockout mice (C57BL/6J-Mfsd8em1C/Cya) were custom generated on a C57BL/6J background using CRISPR/Cas9-mediated genome editing (Cyagen). The targeted allele contains a 644-bp deletion within the *Mfsd8* locus. The conditional LysoTag mouse (Rosa26LSL-TMEM192-3×HA; Jackson Laboratory, stock no. 035401) was crossed with CMV-Cre transgenic mice (B6.C-Tg(CMV-cre)1Cgn/J; Jackson Laboratory, stock no. 006054) to excise the loxP-flanked STOP cassette and generate constitutive TMEM192-3×HA expression. Mice carrying the recombined LysoTag allele were subsequently maintained as a constitutive LysoTag line and crossed with *Mfsd8^−/−^* mice to generate *Mfsd8^+/−^;LysoTag^+^* animals. *Mfsd8^+/−^;LysoTag^+/-^* mice were then crossed with *Mfsd8^−/−^* mice to generate the experimental cohorts used in this study, including *Mfsd8^−/−^ LysoTag^+/-^* and *Mfsd8^+/-^*. Littermate Mfsd8^−/−^; *LysoTag^-/-^* and Mfsd8^+/−^; *LysoTag^-/-^* mice were used as background-matched controls. Both male and female mice were used for all experiments. All procedures involving animals were conducted in accordance with protocols approved by the Institutional Animal Care and Use Committee (IACUC) of King Abdullah University of Science and Technology (KAUST) (protocol no. 23IACUC009) and complied with institutional guidelines for animal welfare.

### Mouse genotyping

Genomic DNA was isolated from ear biopsies using QuickExtract DNA Extraction Solution (Biosearch Technologies, UK), and PCR was performed using GoTaq DNA polymerase (Promega, USA). Genotyping of the Mfsd8 locus was performed using a three-primer multiplex PCR assay. Forward primer F1 and reverse primer R1 flank the targeted deletion and amplify both alleles, generating a 1129-bp product from the wild-type allele and a 485-bp product from the knockout allele containing the 644-bp deletion. Forward primer F2 is located within the deleted region and, together with R1, amplifies a 584-bp product only from the intact wild-type allele. Primer sequences were as follows: F1, 5′-ATACAGTCCTAGAATCCAGGGAAA-3′; F2, 5′-GAAGTCTGTGAGGATTCTCTACCT-3′; and R1, 5′-AACAGTGTAGGGGACACAGTGAAA-3′. PCR was performed with all three primers in multiplex under the following conditions: 95 °C for 3 min; 35 cycles of 95 °C for 30 s, 58 °C for 35 s, and 72 °C for 1 min; followed by a final extension at 72 °C for 5 min. Genotyping of the Rosa26LSL-TMEM192-3×HA (LysoTag) allele was performed as previously described.^1^

### Rapid isolation of lysosomes from brain and liver tissues (LysoIP)

Following euthanasia by cervical dislocation, whole brains were rapidly collected for metabolomic analyses, whereas one cerebral hemisphere was collected for proteomic analyses. For liver studies, two 4-mm biopsy cores were obtained from the largest liver lobe. Brain and liver tissues were processed immediately after collection using the LysoIP protocol as previously described.^1^ To minimize variability arising from tissue handling and processing times, mice were randomly assigned and processed in pairs, with tissues from each pair collected and processed before proceeding to the next batch.

### Protein analyses

Input and lysosomal fractions were lysed in ice-cold lysis buffer containing 50mM HEPES pH 7.4, 40 mM NaCl, 1% Triton X-100, 10 mM β-glycerol phosphate, 10 mM pyrophosphate, 30 mM sodium fluoride, 1.5 mM sodium orthovanadate, 2 mM EDTA and a protease inhibitor cocktail. Samples were incubated on ice for at least 10 min. Input fractions were centrifuged at the maximum centrifuge speed for 10 min at 4 °C, and the supernatants were collected. For lysosomal fractions, magnetic beads were immobilized on a magnetic rack, and the lysosomal lysate was transferred to fresh tubes. Samples were then processed for downstream analyses. Both input and lysosomal fractions were subsequently processed according to the requirements of the downstream application.

### Polar metabolite and lipid analyses

Input and lysosomal fractions for polar metabolite analysis were extracted in 225 μL and 50 μL, respectively, of ice-cold 80% LC–MS-grade methanol containing 500 nM isotope-labelled amino acids as internal standards (Cambridge Isotope Laboratories, USA). Input samples were centrifuged at the maximum centrifuge speed for 10 min at 4 °C, and the supernatants were collected. For lysosomal samples, magnetic beads were immobilized on a magnetic rack, the lysosomal lysate was collected, and samples were subsequently centrifuged at the maximum centrifuge speed for 10 min at 4 °C. Extracts were transferred to fresh tubes and stored at −80 °C until analysis. Prior to LC–MS analysis, samples were thawed on ice, vortexed for 10 min at 4 °C, and centrifuged at 17,000 × g to remove insoluble material. An appropriate volume of the supernatant was transferred to LC–MS-compatible polypropylene autosampler vials for analysis.

For lipid extraction, 800 μL of chloroform:methanol (2:1, v/v) containing 750 ng/mL SPLASH LipidoMIX internal standards (Avanti Polar Lipids, USA) was added to both input and lysosomal fractions and vortexed for 1 h at 4 °C. Subsequently, 160 μL of 0.9% (w/v) NaCl solution was added, and samples were vortexed for an additional 10 min at 4 °C. Samples were then centrifuged at 3,000 × g for 15 min at 4 °C to induce phase separation. The lower organic phase containing lipids was collected and dried under vacuum using a SpeedVac. Dried lipid extracts were stored at −80 °C until analysis. Prior to LC–MS analysis, dried lipid samples were reconstituted in 50 μL of acetonitrile:isopropanol:water (13:6:1, v/v/v) and vortexed for 30 min at 4 °C. Samples were centrifuged at 21000 x *g* for 10 min at 4 °C, and the supernatants were transferred to glass insert vials for LC–MS analysis.

### Plasma and urine collection for biomarker analysis

Blood samples were collected from mice by submandibular bleeding using a sterile lancet into Microvette 100 EDTA tubes (Sarstedt, Germany). Plasma was isolated by centrifugation at 2,000 × *g* for 10 min at 4 °C and stored at −80 °C until analysis. For lipidomic analysis, 10 µL of plasma was subjected to lipid extraction as described above. For polar metabolomic analysis, a separate 10 µL plasma aliquot was mixed with 90 µL of extraction solvent containing 75% acetonitrile, 25% methanol, 0.2% formic acid, and 900 nM isotope-labeled amino acid internal standards (Cambridge Isotope Laboratories, USA). Samples were vortexed briefly and centrifuged at maximum speed for 10 min at 4 °C. The resulting supernatants were transferred to clean microcentrifuge tubes for LC–MS analysis.

Urine samples were collected from mice by spontaneous voiding. For lipidomic analysis, 20 µL of urine was mixed with 20 µL of methanol containing internal standards, followed by the addition of 75 µL of methyl tert-butyl ether (MTBE). Samples were vortexed for 20 min at room temperature, followed by the addition of 20 µL of water. After thorough mixing, samples were centrifuged at 13,000 **× *g*** for 5 min at 4 °C, and the upper organic phase was carefully collected without disturbing the interface. The remaining aqueous phase was extracted twice more with fresh MTBE, and the organic fractions were pooled and evaporated to dryness under a gentle stream of nitrogen. Dried lipid extracts were reconstituted in isopropanol (1:1, v/v) before LC–MS analysis.

### LC-MS conditions for lipidomics

Lipid extracts were analyzed using a Vanquish UHPLC system (Thermo Scientific, Germany) coupled to a timsTOF Pro mass spectrometer (Bruker Daltonics, Bremen, Germany) equipped with an electrospray ionization (ESI) source.

Chromatographic separation was performed using a Thermo Scientific Accucore C30 column (2.1 × 150 mm, 2.6 μm particle size, 150 Å pore size) maintained at 45 °C and operated at a flow rate of 0.26 mL min⁻¹. Mobile phase A consisted of acetonitrile/water (60:40, v/v) containing 10 mM ammonium formate and 0.1% formic acid, whereas mobile phase B consisted of isopropanol/acetonitrile (90:10, v/v) containing 10 mM ammonium formate and 0.1% formic acid. Lipids were separated using the following gradient: 30% B for 0–0.1 min, increased to 43% B at 2 min, 55% B at 2.1 min, 65% B at 12 min, 85% B at 18 min, and 100% B at 20 min. The column was maintained at 100% B until 25 min, followed by re-equilibration at 30% B from 25.1 to 31 min. Injection volumes ranged from 3–10 µL depending on sample concentration and sample availability. Typically, 5 µL was injected for LysoIP samples, whereas 3 µL was injected for whole-tissue extracts.

Mass spectrometric analysis was performed in negative electrospray ionization mode. Data were acquired in PASEF mode over an m/z range of 100–1,350. TIMS was operated with an ion mobility range of 0.44–1.78 V s cm⁻² (1/K□) and a ramp time of 100 ms. Source parameters were set as follows: capillary voltage, 4,500 V; end plate offset, 500 V; nebulizer pressure, 3.5 bar; dry gas flow, 10 L min⁻¹; and dry gas temperature, 260 °C; sheath gas temperature 350 °C; and sheath gas flow, 5 L min⁻¹.

MS/MS spectra were acquired in PASEF mode using two PASEF ramps per acquisition cycle, resulting in a total cycle time of 0.32 s. Precursor ions were selected for fragmentation using an intensity threshold of 100 counts and a target intensity of 4,000 counts. Precursors were fragmented using a collision energy of 40 eV. Active exclusion was enabled with release after 0.10 min.

### Targeted plasma-lipid analysis by UHPLC–MS/MS

Targeted lipid analysis was performed using a Vanquish ultra-high-performance liquid chromatography (UHPLC) system coupled to a TSQ Altis Plus triple-quadrupole mass spectrometer (Thermo Fisher Scientific). Chromatographic separation was achieved on an Accucore C30 reversed-phase column (150 × 2.1 mm, 2.6 µm particle size, 150 Å pore size; Thermo Fisher Scientific) maintained at 45 °C, with a flow rate of 0.26 ml min⁻¹. Mobile phase A consisted of acetonitrile and water (60:40, v/v) containing 10 mM ammonium formate and 0.1% formic acid, whereas mobile phase B consisted of isopropanol and acetonitrile (90:10, v/v) containing 10 mM ammonium formate and 0.1% formic acid. The chromatographic gradient was programmed as follows: 0–0.1 min, 30% B; 0.1–2 min, 30–43% B; 2–2.1 min, 43–55% B; 2.1–12 min, 55–65% B; 12–18 min, 65–85% B; and 18–20 min, 85–100% B. The mobile phase was maintained at 100% B until 25 min, returned to 30% B at 25.1 min and held at the initial conditions until 31 min for column re-equilibration. The autosampler temperature was maintained at 4 °C. Injection volumes was 10 ul. Mass spectrometric detection was performed using electrospray ionization (ESI) in negative-ion mode. The source parameters were set as follows: spray voltage, 3,500 V; sheath gas, 50 arbitrary units; auxiliary gas, 10 arbitrary units; sweep gas, 1 arbitrary unit; ion transfer tube temperature, 325 °C; and vaporizer temperature, 350 °C. Data were acquired in multiple reaction monitoring (MRM) mode with a dwell time of 73.3 ms. The mass resolutions of the first (Q1) and third (Q3) quadrupoles were set to 0.7 and 1.2 Da full width at half maximum (FWHM), respectively, and the collision-induced dissociation gas pressure was maintained at 1.5 mTorr. The following precursor-to-product ion transitions and corresponding collision energies were monitored: lysophosphatidylglycerol (LPG 22:6), *m/z* 555.5 → 283.1 (23 eV) and 555.5 → 327.1 (21 eV); Lipid species were detected on the basis of their chromatographic retention and characteristic MRM transitions.

### Chiral separation of lipids by UHPLC–MS/MS

Chiral lipid separation was performed using a Vanquish ultra-high-performance liquid chromatography (UHPLC) system coupled to a TSQ Altis Plus triple-quadrupole mass spectrometer (Thermo Fisher Scientific). Chromatographic separation was achieved on a CHIRAL ART Cellulose-SZ column (250 × 2.0 mm, 3 µm; YMC, catalogue no. KSZ99S03-2502WT). Mobile phase A consisted of methanol and water (80:20, v/v) containing 10 mM ammonium formate, and mobile phase B consisted of isopropanol and methanol (80:20, v/v) containing 10 mM ammonium acetate. The flow rate was maintained at 0.125 ml min⁻¹, and the column and autosampler temperatures were maintained at 10 °C and 4 °C, respectively. The injection volume was 2 µl. The chromatographic gradient was as follows: 0–10 min, 5% B; 10– 20 min, 5–10% B; 20–30 min, 10–50% B; 30–33 min, 50–70% B; 33–35 min, 70–95% B; and 35–40 min, 95% B. The gradient was returned to 5% B at 40.01 min, and the column was re-equilibrated at the initial conditions until 50 min. Mass spectrometric detection was performed using electrospray ionization (ESI) in negative-ion mode. The source parameters were set as follows: spray voltage, 2,500 V; sheath gas, 50 arbitrary units; auxiliary gas, 10 arbitrary units; sweep gas, 1 arbitrary unit; ion transfer tube temperature, 325 °C; and vaporizer temperature, 350 °C. Data were acquired in multiple reaction monitoring (MRM) mode with a dwell time of 73.3 ms. The mass resolutions of the first (Q1) and third (Q3) quadrupoles were set to 0.7 and 1.2 Da full width at half maximum (FWHM), respectively, and the collision-induced dissociation gas pressure was maintained at 1.5 mTorr. The following precursor-to-product ion transitions and corresponding collision energies were monitored: lysophosphatidylglycerol (LPG)(22:6), *m/z* 555.3 → 283.1 (23 eV) and 555.3 → 327.1 (21 eV); bis(monoacylglycero)phosphate (BMP)(18:1/18:1), *m/z* 773.5 → 281.2 (38 eV) and 773.5 → 491.35 (29 eV); and BMP(22:6/22:6), *m/z* 865.8 → 283.1 (32 eV) and 865.8 → 327.1 (29 eV). Stereoisomers of each lipid species were monitored using identical MRM transitions and discriminated on the basis of their chromatographic retention on the chiral stationary phase.

### Lipid identification and data processing

Raw LC–MS/MS data were processed using MetaboScape (version 2025b; Bruker Daltonics, Bremen, Germany). Molecular feature extraction, retention time alignment, and peak integration were performed using the T-ReX 4D workflow. Feature detection was conducted using an intensity threshold of 200 counts, a minimum 4D peak size of 100 data points, and an m/z range of 50–2,000. Molecular features were grouped based on accurate mass, retention time, isotopic pattern, and ion mobility information.

Lipid annotation was performed using the embedded MetaboScape lipid database, the LIPID MAPS database, and the MS-DIAL Tandem Atlas v69 negative-ion spectral library. Only annotations supported by MS/MS spectra were considered for downstream analyses, and primary ion reassignment was enabled during feature annotation.^2–4^ Annotation confidence was assessed using accurate mass, retention time, isotopic pattern matching (mSigma), MS/MS fragmentation scores, and collision cross-section (CCS) values. Database searches were performed using mass tolerances of 2–5 ppm, retention time tolerances of 0.1–0.7 min where applicable, and CCS tolerances ranging from 1–5%, depending on the reference database. Lipid annotations were validated using MS/MS spectral matching and CCS agreement with reference library entries. Quantitative analysis was based on integrated peak areas. Lipid abundances were normalized to the corresponding SPLASH Lipidomix internal standards and sample input prior to statistical analysis. Differential abundance analysis was performed using a two-sided Student’s t-test, and lipid species exhibiting a fold change ≥2 and a p-value <0.05 were considered significantly altered.

### SP3-based proteomic sample preparation

Proteins recovered from LysoIP eluates were processed using the single-pot, solid-phase-enhanced sample preparation (SP3) method as previously described.^5^ Proteins were reduced with 10 mM tris (2-carboxyethyl)phosphine (TCEP) at 37 °C for 30 min and alkylated with 50 mM iodoacetamide for 30 min at room temperature (RT) in the dark. Samples were incubated with a mixture of hydrophilic and hydrophobic carboxylate-coated paramagnetic beads at a bead-to-protein ratio of 10:1 (w/w) in 50% (v/v) ethanol to facilitate protein binding. Beads were recovered by magnetic separation and washed three times with 80% (v/v) ethanol to remove residual contaminants. Proteins were digested on-bead with sequencing-grade trypsin at an enzyme-to-protein ratio of 1:25 in 100 mM triethylammonium bicarbonate (TEAB) buffer at 37 °C overnight (∼18 h). Following digestion, peptides were collected by magnetic separation, dried by vacuum centrifugation, and reconstituted in 0.1% formic acid prior to LC–MS/MS analysis.

### Proteomic data acquisition and data processing

For each sample, approximately 200 ng of peptides was analyzed using a timsTOF Pro 2 mass spectrometer coupled to a nanoElute 2 UHPLC system (Bruker Daltonics, Bremen, Germany). Peptides were loaded directly onto an Aurora RP-C18 analytical column (75 μm × 250 mm, 1.6 μm particle size, 120 Å pore size; IonOpticks, Australia) and separated at a flow rate of 250 nL min⁻¹ with the column maintained at 50 °C. Mobile phase A consisted of 0.1% formic acid in water, and mobile phase B consisted of 0.1% formic acid in acetonitrile. Peptides were separated using an 75 min gradient comprising 2–25% B over 60 min, followed by 25–37% B over 5 min, an increase to 95% B over 5 min, and a 5 min hold at 95% B. Eluting peptides were ionized using a CaptiveSpray nano-electrospray ionization source (Bruker Daltonics, Bremen, Germany) operated at 1.5 kV, with a source temperature of 180 °C and a dry gas flow of 3 L min⁻¹. Data were acquired in diaPASEF mode as previously described.^6^ The acquisition scheme consisted of 24 diaPASEF windows spanning an *m/z* range of 400–1,000 and an ion mobility range of 0.64– 1.45 Vs cm⁻². Collision energy was linearly ramped from 20.0 eV at 0.6 (1/K□) to 52.0 eV at 1.35 (1/K□). MS and MS/MS spectra were acquired over an *m/z* range of 100–1,700, with TIMS accumulation and ramp times both set to 100 ms.

Raw diaPASEF data were analyzed using DIA-NN (v1.9) in library-free mode against the UniProt mouse reference proteome (UP000000589_2025_05_06) supplemented with common contaminants. Databases searches were performed using trypsin/P specificity with up to one missed cleavage, carbamidomethylation of cysteine as a fixed modification, and protein N-terminal acetylation and methionine oxidation as variable modifications. An in silico spectral library was generated by DIA-NN using deep learning–based prediction of peptide fragmentation patterns, retention times, and ion mobilities. Peptide lengths of 7–30 amino acids, precursor charge states of 2–4, precursor *m/z* values of 300–1800, and fragment *m/z* values of 200–1800 were considered. False discovery rates (FDRs) at both the precursor- and protein group levels were controlled at 1% using the target–decoy approach.

### Differential protein abundance in brain LysoIPs

Differential protein abundance analysis was performed on LysoIP samples isolated from the brains of *Mfsd8^+/−^* and *Mfsd8^−/−^* mice. Protein abundances were obtained from DIA-NN analysis of diaPASEF data. A total of 1,177 LysoIP-enriched proteins were included in the analysis. Proteins were considered LysoIP-enriched if their abundance exceeded the mean signal detected in mockIP controls by at least 1.2-fold in at least one genotype group. The LysoTag protein TMEM192 was retained in the analysis to evaluate potential genotype-dependent differences in LysoIP efficiency and lysosome recovery that could confound protein abundance measurements.

Differential protein abundance between *Mfsd8^−/−^* and *Mfsd8^+/−^* samples was calculated using the mean protein abundance ratio (*Mfsd8^−/−^* / *Mfsd8^+/−^*) after background correction based on mockIP controls. Statistical significance was assessed using an unpaired two-tailed Student’s t-test. Proteins with a P-value < 0.05 and an absolute log2 fold change ≥ 1 were considered significantly differentially abundant, with positive values indicating increased abundance and negative values indicating depletion in *Mfsd8^−/−^* LysoIPs relative to *Mfsd8^+/−^* controls.

### Protein extraction, quantification and immunoblotting

Cells cultured in 6-well plates were washed with ice-cold phosphate-buffered saline (PBS). Cells were scraped directly in the wells using 200 µL of ice-cold RIPA buffer supplemented with protease inhibitor cocktail and incubated on ice for 20 min. Lysates were clarified at 14,000– 16,000 × g for 10 min at 4°C. Supernatants were retained and stored at −80°C. Protein concentrations were determined using the Pierce™ BCA Protein Assay Kit (Thermo Scientific), according to the manufacturer’s instructions. Equal amounts of protein were mixed with SDS-PAGE loading buffer supplemented with β-mercaptoethanol. Protein lysates were separated by SDS–PAGE on 4–20% Novex WedgeWell Tris-Glycine Mini Gels (Thermo Fisher Scientific, USA) at 120 V and transferred onto 0.45 μm PVDF membranes (MilliporeSigma, USA) at 45 V for 130 min. Membranes were blocked in 5% non-fat milk in Tris-buffered saline containing Tween-20 (TBST) for 1 h at RT and incubated overnight at 4 °C with primary antibodies diluted in 5% bovine serum albumin (BSA) (Sigma-Aldrich, USA) in TBST. Following washing with TBST, membranes were incubated with the corresponding HRP-conjugated secondary antibodies (1:4,000) in 5% non-fat milk in TBST for 1 h at RT. Signals were detected using Pierce ECL Plus Western Blotting (WB) Substrate (Thermo Fisher Scientific, USA) and acquired using a ChemiDoc imaging system (Bio-Rad, USA).

### Immunofluorescence assays in cells

Glass coverslips (18-mm) (Marienfield, Germany) were precoated with 10 µg/mL fibronectin for 2 h at 37°C. Cells were then seeded at a density of 60,000 cells per coverslip and cultured at 37°C in a humidified atmosphere containing 5% CO₂. After 48 hours, cells were fixed with 4% paraformaldehyde (PFA) (Electron Microscopy Sciences, USA) for 10 minutes, permeabilized with 0.2% Triton X-100 for 20 min, and blocked with 5% normal goat serum (Invitrogen, USA) for 1 h at room temperature (RT). Cells were then incubated overnight at 4°C with the following primary antibodies: Mouse anti-HA (1:100) and rabbit anti-FLAG (1:200). Following primary antibody incubation, cells were incubated with Alexa Fluor-conjugated secondary antibodies (1:400): Alexa Fluor 488-conjugated anti-rabbit IgG F(ab′) and Alexa Fluor 647-conjugated anti-mouse IgG F(ab′), for 1 h at RT. Coverslips were then mounted onto glass slides (Fisherbrand, USA) using fluoromount (SouthernBiotech, USA). Images were acquired as z-stacks using a Mica Microhub imaging system (Leica Microsystems), and maximum-intensity projections were generated using Fiji software.

### Live cell imaging

µ-Slide 8 Well glass-bottom chambers (Ibidi, Germany) were precoated with 10 µg/mL fibronectin for 2 h at 37°C. Cells were then seeded into each well at a density of 10,000 cells and cultured at 37°C in a humidified atmosphere containing 5% CO₂. After 48 h, cells were incubated with LysoTracker Red DND-99 (Invitrogen, Thermo Fisher Scientific) in phenol red-free DMEM for 45 min at 37°C. Live-cell imaging was then performed using a Mica MicroHub imaging system (Leica Microsystems), and maximum-intensity projections were generated using Fiji software.

### Cell lines and culture conditions

Human embryonic kidney HEK293T cells were obtained from ATCC and authenticated by STR profiling. HEK293T cells and patient-derived primary fibroblasts were maintained in complete medium consisting of Dulbecco’s modified Eagle’s medium (DMEM) containing GlutaMAX (Gibco) supplemented with 10% heat-inactivated fetal bovine serum (FBS; Thermo Fisher Scientific), GlutaMAX (Gibco), and penicillin-streptomycin (Thermo Fisher Scientific), hereafter referred to as complete medium, unless otherwise specified. All cells were cultured at 37°C in a humidified atmosphere containing 5% CO₂.

### Human skin biopsies, and patient-derived fibroblast generation

Patient-derived primary fibroblasts (M8P6) were established from an individual harboring a homozygous splice-site variant in MFSD8 (198+2T>C). Skin punch biopsies were obtained from pediatric individuals with genetically confirmed MFSD8 disease. As the participant was a minor, written informed consent was obtained from parents or legally authorized representatives. Biopsy collection was performed at King Fahad Medical City (KFMC; Riyadh, Saudi Arabia) under protocols approved by the Institutional Review Boards of KFMC (IRB No. 25-331) and King Abdullah University of Science and Technology (KAUST; Protocol No. 23IBEC059). Informed consent was obtained from participants or their legal guardians. Subsequent use of patient-derived fibroblasts at King Abdullah University of Science and Technology (KAUST) was approved by the KAUST Institutional Biosafety and Ethics Committee (IBEC approval no. 23IBEC059). All procedures were conducted in accordance with the principles of the Declaration of Helsinki. Skin biopsy specimens were transferred to KAUST, where primary fibroblasts were established using standard tissue explant culture procedures. Briefly, biopsy samples were minced into small fragments and cultured in Dulbecco’s modified Eagle medium (DMEM) supplemented with 10% fetal bovine serum and 1% penicillin–streptomycin at 37 °C in a humidified atmosphere containing 5% CO2. Fibroblasts were expanded and maintained under standard culture conditions before use in downstream experiments.

For immortalization, primary fibroblasts were transduced with lentiviral particles expressing human telomerase reverse transcriptase (hTERT). Cells were seeded at a density of 1 × 10□ cells per well in six-well plates containing 2 mL of complete medium. After 24 h, the medium was replaced with fresh complete medium supplemented with 8 µg/mL polybrene, and 10 µL of hTERT-expressing lentiviral suspension was added to each well. Non-transduced cells were maintained as controls. After 24 h, the virus-containing medium was replaced with fresh complete medium. Following a 72-h recovery period, cells were trypsinized, expanded, and subjected to selection with hygromycin. Selection medium was replaced every 2 days for approximately 1 week to enrich for hTERT-transduced fibroblasts. Surviving cells were subsequently expanded and maintained under standard culture conditions.

### Generation of MFSD8-knockout cell lines

MFSD8 KO HEK293T cell lines were established by CRISPR-Cas9-mediated genome editing using two independent guide RNAs (sgRNAs): sg1-*MFSD8*, 5′-GGATTGTTGGGAATTGGAGC-3′; sg2-*MFSD8*, 5′-CTGGGCCAGATGAATCACCG-3′. A non-targeting sgRNA (sgNTC, 5′-GGGACGCGAAAGAAACCAGT-3′) was used to generate control cell lines. Individual sgRNAs were cloned into the Cas9- and GFP-expressing PX458 plasmid, HEK293T cells were seeded at a density of 1.2 × 10□ cells per 6-cm dish and transfected the following day with 1.5 µg of the respective sgRNA-PX458 plasmid using 12 µg of polyethylenimine (PEI). At 48 h post-transfection, GFP-positive cells were isolated by fluorescence-activated cell sorting (FACS) and seeded individually into 96-well plates containing DMEM with GlutaMAX supplemented with 30% FBS and penicillin-streptomycin. Following clonal expansion, genomic regions spanning the targeted loci were PCR-amplified and subjected to Sanger sequencing and Oxford Nanopore sequencing (ONT). Editing outcomes were assessed using the Inference of CRISPR Edits (ICE) analysis tool (Synthego), and individual clones were selected for subsequent experiments based on their editing profiles.

### Cloning and site-directed mutagenesis

Human MFSD8 was cloned from human cDNA. All plasmid constructs were generated using standard restriction enzyme-based cloning techniques. Disease-associated variants were generated by site-directed mutagenesis to introduce pathogenic mutations corresponding to those identified in patients and investigated in this study. Site-directed mutagenesis was performed using Phusion Green Hot Start II High-Fidelity PCR Master Mix (Thermo Fisher Scientific). For each mutation, separate PCR reactions were prepared using either the forward or reverse mutagenic primer. Following five initial amplification cycles, the corresponding reactions were combined and subjected to an additional 18 cycles. PCR amplification was performed with an initial denaturation at 98°C for 30 s, followed by denaturation at 98°C for 10 s, annealing at 56°C for 20 s, and extension at 72°C for 5 min, with a final extension at 72°C for 4 min. Amplified products were treated with FastDigest DpnI (Thermo Fisher Scientific) at 37°C for 2 h to digest parental template DNA, followed by transformation into chemically competent *Escherichia coli* DH5α competent cells (Thermo Fisher Scientific). All mutations were verified by Sanger sequencing.

### Virus production and transduction

Recombinant viral particles were produced in HEK293T cells by co-transfection with the respective expression vector (1 µg), VSV-G pseudotyping plasmid (120 ng), and dVPR packaging plasmid (900 ng) using polyethylenimine (PEI) transfection reagent. For retroviral production, the dVPR packaging plasmid was replaced with a Gag-Pol-expressing retroviral packaging plasmid. At 16 h post-transfection, the medium was replaced with fresh complete medium. Virus-containing supernatants were collected 36 h after medium replacement and used for subsequent transduction of target cells. For transduction, 1-2 × 10□ target cells were seeded into six-well plates and exposed to 100–250 µL of viral supernatant in complete medium containing 8 µg/mL polybrene. Viral entry was facilitated via spin infection by centrifugation at 2,200 rpm for 45 min at 37°C, followed by incubation for 16 h. The virus-containing medium was subsequently replaced with fresh culture medium supplemented with the appropriate selection antibiotic, and cells were maintained under selection for at least 72 h.

### Lysosomal immunopurification (LysoIP) and lipidomic and metabolomic extraction

Lysosomes were isolated by immunoaffinity purification (LysoIP) using a previously established method (Abu-Remaileh et al., 2017), with modifications. HEK293T cells expressing HA-tagged TMEM192 were cultured in 15-cm dishes until approximately 95% confluent. For metabolomic analysis, cells were treated with 8 nM LysoTracker Red DND-99 (Invitrogen) in complete medium for 1 h before harvesting. Cells were washed twice with 5 mL of ice-cold phosphate-buffered saline (PBS), scraped into 1 mL of ice-cold potassium phosphate-buffered saline (KPBS; 136 mM KCl, 10 mM KH PO□, pH 7.25), and centrifuged at 1,000 × g for 2 min at 4°C. Cell pellets were resuspended in 1 mL of KPBS, and 25 µL was reserved as the whole-cell (WC) fraction. The remaining suspension was homogenized with 20 strokes using a Dounce homogenizer and centrifuged at 1,000 × g for 2 min at 4°C to remove nuclei and cellular debris. The lysosome-containing supernatant was incubated with 100 µL of prewashed anti-HA magnetic beads for 3 min at 4°C with gentle rotation. Bead-bound lysosomes were washed three times with ice-cold KPBS. For metabolomic analysis, metabolites from immunopurified lysosomal (IP) and corresponding whole cell (WC) fractions were extracted as described above in polar metabolite and lipid analyses. For lipidomic analysis, lipids from IP and corresponding WC fractions were extracted as described above in polar metabolite and lipid analyses.

### LPG uptake assays using isolated mouse liver lysosomes

Lysosomes were isolated from mouse liver using our established LysoIP protocol, and uptake assays were performed using a method adapted from Adelmann et al. (2020). Freshly dissected liver tissue from *Mfsd8*^+/−^ and *Mfsd8*^−/−^ mice was homogenized in ice-cold KPBS using a Dounce homogenizer (30 strokes). Homogenates were centrifuged at 1,500 × g for 10 min at 4°C to remove nuclei and cellular debris. The resulting supernatants were subjected to a second centrifugation at 1,500 × g for 10 min at 4°C. The clarified supernatants were subsequently incubated with prewashed anti-HA magnetic beads for 30 min at 4°C with gentle agitation. All subsequent procedures were performed in a cold room maintained at 4°C, unless otherwise specified. Bead-bound lysosomes were washed three times with ice-cold KPBS (136 mM KCl, 10 mM KH□PO□, pH 7.25) and resuspended in uptake buffer containing KPBS supplemented with 125 mM sucrose, 2 mM MgCl□, 3 mM dithiothreitol (DTT), and 2 mM ATP, with ATP added immediately before use.

For uptake assays, lysosomal preparations were incubated with deuterium-labeled LPG 22:6 (d5-LPG 22:6) at a final concentration of 30 µM. For competition assays, 3 mM unlabeled LPG 22:6 was added together with 30 µM d5-LPG 22:6. Reactions were incubated at 37°C with continuous agitation (300 rpm), and aliquots were collected at 0, 10, 20, and 30 min. Uptake was terminated by magnetic separation, followed by three washes with ice-cold KPBS containing 0.75% fatty acid-free bovine serum albumin (BSA) to remove unbound and loosely associated lipids. Lysosomal lipids were extracted using 800 µL of chloroform:methanol (2:1, v/v) and processed for liquid chromatography–mass spectrometry (LC-MS) analysis as described below.

To evaluate acyl-chain specificity, lysosomal preparations were incubated individually with d5-LPG 17:0, LPG 18:1, d5-LPG 19:0, or d5-LPG 22:6, and uptake was assessed after 1 min using the transport assay described above. For concentration-dependent uptake assays, isolated lysosomes were incubated with increasing concentrations of d5-LPG 22:6 for 1 min at 37°C. Parallel assays were performed using d7-lysophosphatidylcholine (d7-LPC) to assess substrate selectivity. Concentration-dependent uptake data for d5-LPG 22:6 were fitted by nonlinear regression using the Michaelis–Menten model to estimate the apparent Michaelis constant (K□).

### Cell-based LPG uptake assay

MFSD8-KO and MFSD8-expressing HEK293T cells, including cells expressing untagged MFSD8, 3×FLAG–MFSD8, or 3×FLAG–MFSD8 WT or variants, all stably expressing TMEM192–3×HA (LysoTag), were cultured in 15-cm dishes until approximately 80–90% confluent. Cells were washed with PBS and serum-starved in DMEM for 2 h before treatment with d5-LPG 22:6 at a final concentration of 30 µM. Cells were incubated for 5, 10, 15, or 30 min and harvested on ice at the indicated time points. For substrate-specificity experiments, cells were treated individually with d5-LPG (15:0), d5-LPG (17:0), d5-LPG (19:0), or d5-LPG 22:6 at a final concentration of 10 µM for 10 or 30 min. Following treatment, matched whole-cell (WC) and immunopurified lysosomal (IP) fractions were collected by LysoIP as described above. Lipids were extracted from both fractions and subjected to targeted LC-MS analysis in negative electrospray ionization mode. Targeted analysis included the administered labeled LPG species and d5-LPG 22:6-derived BMP molecular species, including d5-BMP (22:6/22:6), d5-BMP (22:6/18:1), d5-BMP (22:6/16:1), d5-BMP (22:6/20:2), d5-BMP (22:6/18:2), and d5-BMP (22:6/16:0). Chromatographic peak areas corresponding to d5-LPG 22:6 and d5-BMP species were integrated and compared between *MFSD8*-KO and *MFSD8*-addback cells at the indicated time points. Where applicable, peak areas of individual labeled PG or BMP molecular species were summed to assess their combined abundance. Where applicable relative lysosomal lipid recovery was assessed by combining the MS peak area signals of d5-LPG 22:6 and its derived d5-BMP molecular species detected in the IP fraction, and normalizing the summed signal to the corresponding WC d5-LPG 22:6 signal. This normalized value was used to compare relative lysosomal lipid recovery between genotypes rather than absolute lysosomal lipid content.

### Preparation of DOPC–BMP liposomes

Liposomes containing 1,2-dioleoyl-sn-glycero-3-phosphocholine (DOPC) and bis(monoacylglycero)phosphate (BMP) were prepared at DOPC:BMP molar ratios of 30:70 and 50:50 using a thin-film hydration method followed by membrane extrusion. DOPC and BMP were mixed at the indicated molar ratios, and the organic solvents were evaporated under a gentle stream of nitrogen to generate a thin lipid film. The dried lipid films were subsequently hydrated in phosphate-buffered saline (PBS) to obtain the desired final lipid concentration.

The resulting lipid suspensions were subjected to membrane extrusion through a 400-nm polycarbonate membrane for 12 passes to obtain liposome preparations with a more uniform size distribution. Liposomes were prepared at a total lipid concentration of approximately 12.26 mM, corresponding to final BMP concentrations of 8.58 mM and 6.13 mM for the 30:70 and 50:50 DOPC:BMP formulations, respectively.

### *In vivo* BMP rescue

Male *Mfsd8*^−/−^ mice aged 26–27 weeks were administered DOPC–BMP liposomes (50:50 molar ratio) by intravenous injection via the tail vein. Liposomes were prepared as described above, with a total lipid concentration of approximately 12.26 mM (6.13 mM BMP). Each mouse received 150 µL of the liposome suspension, followed by a second injection of the same volume and concentration 12 h later. Six hours after the second injection, mice were euthanized by cervical dislocation, and livers were immediately collected.

Two liver biopsy samples were obtained from each mouse and processed independently for lysosomal immunopurification (LysoIP), as described above. One LysoIP preparation was used for lipidomic analysis, while the second was used for immunoblotting. Lipids were extracted from the immunopurified lysosomal fractions and analyzed by liquid chromatography–mass spectrometry (LC–MS) as described in the lipid extraction and lipidomics sections above.

### Mouse plasma phospholipase activity

Plasma-mediated BMP hydrolysis was assessed by monitoring LPG formation following incubation with exogenous BMP substrates. BMP (18:1/22:6) and BMP (16:0/20:4) were incorporated into DOPC-containing liposomes at a BMP:DOPC molar ratio of 70:30, as described above. Plasma samples from *Mfsd8*^+/−^ and *Mfsd8*^−/−^ mice were incubated with BMP-containing liposomes in Tris-HCl buffer (pH 7.4) supplemented with CaCl□. Each 100 µL reaction contained 20 µL of mouse plasma, 5 µL of BMP-containing liposomes, and 75 µL of reaction buffer. Reactions were incubated at 37°C, and aliquots were collected at 0, 10, 30, and 60 min. Heat-inactivated plasma and reactions lacking plasma were included as controls. Lipids were subsequently extracted using chloroform:methanol and analyzed by LC–MS/MS. BMP hydrolysis was assessed by monitoring the formation of LPG (22:6), LPG (18:1), LPG (16:0), and LPG (20:4), and comparing their abundance between *Mfsd8*^+/−^ and *Mfsd8*^−/−^ plasma samples.

### Lysosomal lipid hydrolysis assays

Lysosomal lipid hydrolysis assays were performed using liver lysosomes isolated from *Mfsd8*^+/−^ and *Mfsd8*^−/−^ mice expressing LysoTag. Lysosomes were purified by LysoIP as described above. Following isolation, lysosomes were disrupted by hypotonic lysis in 700 µL of ultrapure water at 37 °C for 30 min. Lysosomal extracts were centrifuged at 2000 × *g*, and the supernatants were collected and adjusted to pH 4.5-5 using 3 M sodium acetate buffer (pH 4.5) for subsequent enzymatic assays. Lysosomal extracts were incubated separately with isotope-labeled phosphatidylcholine (d9-PC 22:6/16:0), sphingomyelin (d9-SM d18:1/15:0), C18 glucosylceramide (d5-GlcCer), or C24:1 GM1 (d18:1/24:1), each at a final concentration of 10 µM. Reactions were incubated at 37 °C, and aliquots (50 µL) were collected at 0, 10, 30, and 60 min for lipid extraction and targeted liquid chromatography–mass spectrometry (LC–MS) analysis. Lipid hydrolysis was evaluated by monitoring the time-dependent depletion of the administered substrates and formation of their corresponding products, including d9-lysophosphatidylcholine (d9-LPC 16:0), ceramide (d18:1/15:0), d5-sphingosine and ceramide (d18:0/24:1). Substrate turnover and product accumulation were compared between *Mfsd8*^+/−^and *Mfsd8*^−/−^ lysosomal preparations.

### Lipid extraction from human plasma

Human peripheral blood samples were collected from individuals with genetically confirmed CLN7 disease and control participants into EDTA-containing tubes. Human sample collection and research procedures were approved by the Institutional Review Boards of King Abdullah University of Science and Technology (KAUST; Protocol No. 23IBEC059) and King Fahad Medical City (KFMC; IRB No. 25-331). Written informed consent was obtained from participants or their parents or legally authorized representatives, as appropriate. All procedures were conducted in accordance with the principles of the Declaration of Helsinki.

Blood samples were transported on ice and centrifuged at 1,000 × g for 2 min to separate the plasma from cellular components. The resulting plasma was carefully collected without disturbing the buffy coat or erythrocyte layer. Lipids were extracted from 150 µL of human plasma using a modified chloroform–methanol extraction method. Briefly, 800 µL of chloroform:methanol (2:1, v/v) was added to each sample, followed by shaking for 1 h at 4 °C. Subsequently, 160 µL of LC–MS-grade water was added, and the samples were vortexed for an additional 10 min at 4 °C. Samples were then centrifuged at 3,000 × g for 15 min at 4 °C to induce phase separation, and the lower organic phase was carefully collected. The remaining upper phase was subjected to a second extraction with 400 µL of chloroform, followed by vortexing and centrifugation under the same conditions. The lower organic phases from both extraction steps were combined and evaporated to dryness under a gentle stream of nitrogen before subsequent LC–MS analysis.

### Structural modeling and analysis

Protein structure predictions were generated using AlphaFold 3.^7^ The MFSD8 amino acid sequence was obtained from UniProt (Q8NHS3). Each prediction was run on the AlphaFold Server using five different random seeds. Predictions with the highest confidence were visualized and analyzed in UCSF ChimeraX.^8^

### Multiple sequence alignment (MSA)

Protein sequences were retrieved from UniProt: Q8NHS3 (Human), Q8BH31 (Mouse), Q6GPQ3 (Frog), A0A8V0Y2G4 (Chicken), and Q0VA82 (Zebrafish). Sequences were aligned using Clustal Omega and visualized using ESPript 3.0.^9,10^

### Data preparation and statistical analysis

Quantitative data were analysed and plotted using Microsoft Excel (v.16.109) and GraphPad Prism (v.11). Statistical analyses were performed in GraphPad Prism two-tailed unpaired Student’s *t*-tests unless otherwise indicated. Data are presented as mean ± standard error of the mean (SEM). All quantitative measurements were obtained from independent biological replicates. Immunoblotting and immunofluorescence (IF) images are representative of independent experiments, with the number of biological replicates or independent experiments indicated in the respective figure legends. Principal component analysis (PCA) was performed using ClustVis (https://biit.cs.ut.ee/clustvis/). Schematic illustrations were created using BioRender (BioRender.com; accessed 2026), and final figure assembly and formatting were performed in Adobe Illustrator (Adobe Inc.).

## Notes

### Competing Interest Statement

The authors have declared no competing interest.

## REFERENCES

1 Jalanko, A. & Braulke, T. Neuronal ceroid lipofuscinoses. Biochim Biophys Acta 1793, 697–709 (2009). 10.1016/j.bbamcr.2008.11.004

2 Haltia, M. The neuronal ceroid-lipofuscinoses: from past to present. Biochim Biophys Acta 1762, 850–856 (2006). 10.1016/j.bbadis.2006.06.010

3 Siintola, E. et al. The novel neuronal ceroid lipofuscinosis gene MFSD8 encodes a putative lysosomal transporter. Am J Hum Genet 81, 136–146 (2007). 10.1086/518902

4 Kousi, M. et al. Mutations in CLN7/MFSD8 are a common cause of variant late-infantile neuronal ceroid lipofuscinosis. Brain 132, 810–819 (2009). 10.1093/brain/awn366

5 Pasquetti, D. et al. Linear Diagnostic Procedure Elicited by Clinical Genetics and Validated by mRNA Analysis in Neuronal Ceroid Lipofuscinosis 7 Associated with a Novel Non-Canonical Splice Site Variant in MFSD8. Genes (Basel) 14 (2023). 10.3390/genes14020245

6 Pao, S. S., Paulsen, I. T. & Saier, M. H., Jr. Major facilitator superfamily. Microbiol Mol Biol Rev 62, 1–34 (1998). 10.1128/MMBR.62.1.1-34.1998

7 Wang, Y. et al. CLN7 is an organellar chloride channel regulating lysosomal function. Sci Adv 7, eabj9608 (2021). 10.1126/sciadv.abj9608

8 Laqtom, N. N. et al. CLN3 is required for the clearance of glycerophosphodiesters from lysosomes. Nature 609, 1005–1011 (2022). 10.1038/s41586-022-05221-y

9 Medoh, U. N. et al. The Batten disease gene product CLN5 is the lysosomal bis(monoacylglycero)phosphate synthase. Science 381, 1182–1189 (2023). 10.1126/science.adg9288

10 Sheokand, P. K. et al. The Batten disease protein CLN8 is a stereospecific acyltransferase in bis(monoacylglycero)phosphate biosynthesis. Nat Cell Biol 28, 2068–2077 (2026). 10.1038/s41556-026-02061-0

11 Hobert, J. A. & Dawson, G. A novel role of the Batten disease gene CLN3: association with BMP synthesis. Biochem Biophys Res Commun 358, 111–116 (2007). 10.1016/j.bbrc.2007.04.064

12 Logan, T. et al. Rescue of a lysosomal storage disorder caused by Grn loss of function with a brain penetrant progranulin biologic. Cell 184, 4651–4668 e4625 (2021). 10.1016/j.cell.2021.08.002

13 Brotherus, J., Renkonen, O., Fischer, W. & Herrmann, J. Novel stereoconfiguration in lyso-bis-phosphatidic acid of cultured BHK-cells. Chem Phys Lipids 13, 178–182 (1974). 10.1016/0009-3084(74)90034-6

14 Joutti, A., Brotherus, J., Renkonen, O., Laine, R. & Fischer, W. The stereochemical configuration of lysobisphosphatidic acid from rat liver, rabbit lung and pig lung. Biochim Biophys Acta 450, 206–209 (1976). 10.1016/0005-2760(76)90092-8

15 Abe, A., Hinkovska-Galcheva, V., Bouchev, P., Bouley, R. & Shayman, J. A. The role of lysosomal phospholipase A2 in the catabolism of bis(monoacylglycerol)phosphate and association with phospholipidosis. J Lipid Res 65, 100574 (2024). 10.1016/j.jlr.2024.100574

16 Bulfon, D. et al. Functionally overlapping intra- and extralysosomal pathways promote bis(monoacylglycero)phosphate synthesis in mammalian cells. Nat Commun 15, 9937 (2024). 10.1038/s41467-024-54213-1

17 Medoh, U. N. & Abu-Remaileh, M. The Bis(monoacylglycero)-phosphate Hypothesis: From Lysosomal Function to Therapeutic Avenues. Annu Rev Biochem 93, 447–469 (2024). 10.1146/annurev-biochem-092823-113814

18 Kolter, T. & Sandhoff, K. Principles of lysosomal membrane digestion: stimulation of sphingolipid degradation by sphingolipid activator proteins and anionic lysosomal lipids. Annu Rev Cell Dev Biol 21, 81–103 (2005). 10.1146/annurev.cellbio.21.122303.120013

19 Wilkening, G., Linke, T., Uhlhorn-Dierks, G. & Sandhoff, K. Degradation of membrane-bound ganglioside GM1. Stimulation by bis(monoacylglycero)phosphate and the activator proteins SAP-B and GM2-AP. J Biol Chem 275, 35814–35819 (2000). 10.1074/jbc.M006568200

20 Saville, J. T., Lehmann, R. J., Derrick-Roberts, A. L. K. & Fuller, M. Selective normalisation of regional brain bis(monoacylglycero)phosphate in the mucopolysaccharidosis 1 (Hurler) mouse. Exp Neurol 277, 68–75 (2016). 10.1016/j.expneurol.2015.12.012

21 Akgoc, Z. et al. Bis(monoacylglycero)phosphate: a secondary storage lipid in the gangliosidoses. J Lipid Res 56, 1006–1013 (2015). 10.1194/jlr.M057851

22 Else, P. L. The highly unnatural fatty acid profile of cells in culture. Prog Lipid Res 77, 101017 (2020). 10.1016/j.plipres.2019.101017

23 Saleh, M. M. et al. Clinical and Molecular Characteristics of Neuronal Ceroid Lipofuscinosis in Saudi Arabia. Pediatr Neurol 155, 149–155 (2024). 10.1016/j.pediatrneurol.2024.03.004

24 Li, H. et al. Development and validation of a simple and rapid HILIC-MS/MS method for the quantification of low-abundant lysoglycerophospholipids in human plasma. Anal Bioanal Chem 415, 411–425 (2023). 10.1007/s00216-022-04421-9

25 Khan, K. N. et al. Specific Alleles of CLN7/MFSD8, a Protein That Localizes to Photoreceptor Synaptic Terminals, Cause a Spectrum of Nonsyndromic Retinal Dystrophy. Invest Ophthalmol Vis Sci 58, 2906–2914 (2017). 10.1167/iovs.16-20608

26 Aldahmesh, M. A., Al-Hassnan, Z. N., Aldosari, M. & Alkuraya, F. S. Neuronal ceroid lipofuscinosis caused by MFSD8 mutations: a common theme emerging. Neurogenetics 10, 307–311 (2009). 10.1007/s10048-009-0185-1

27 Zare-Abdollahi, D. et al. MFSD8 gene mutations; evidence for phenotypic heterogeneity. Ophthalmic Genet 40, 141–145 (2019). 10.1080/13816810.2019.1592200

28 Steenhuis, P., Froemming, J., Reinheckel, T. & Storch, S. Proteolytic cleavage of the disease-related lysosomal membrane glycoprotein CLN7. Biochim Biophys Acta 1822, 1617–1628 (2012). 10.1016/j.bbadis.2012.05.015

29 Valigi, F., Uebler, L. & Storch, S. Mistargeting and ER retention of CLN7 patient-associated nonsense and sequence deletion mutations as a novel cause for CLN7 disease. Hum Mol Genet (2025). 10.1093/hmg/ddaf089

30 Danyukova, T. et al. Loss of CLN7 results in depletion of soluble lysosomal proteins and impaired mTOR reactivation. Hum Mol Genet 27, 1711–1722 (2018). 10.1093/hmg/ddy076

31 von Kleist, L. et al. A newly generated neuronal cell model of CLN7 disease reveals aberrant lysosome motility and impaired cell survival. Mol Genet Metab 126, 196–205 (2019). 10.1016/j.ymgme.2018.09.009

32 Brandenstein, L., Schweizer, M., Sedlacik, J., Fiehler, J. & Storch, S. Lysosomal dysfunction and impaired autophagy in a novel mouse model deficient for the lysosomal membrane protein Cln7. Hum Mol Genet 25, 777–791 (2016). 10.1093/hmg/ddv615

33 Chua, G. L. et al. Mfsd2a utilizes a flippase mechanism to mediate omega-3 fatty acid lysolipid transport. Proc Natl Acad Sci U S A 120, e2215290120 (2023). 10.1073/pnas.2215290120

34 Nguyen, L. N. et al. Mfsd2a is a transporter for the essential omega-3 fatty acid docosahexaenoic acid. Nature 509, 503–506 (2014). 10.1038/nature13241

35 Kobayashi, T. et al. A lipid associated with the antiphospholipid syndrome regulates endosome structure and function. Nature 392, 193–197 (1998). 10.1038/32440

36 Breithofer, J. et al. Batten disease protein CLN8 enables a non-canonical phospholipid synthesis pathway. Nat Cell Biol 28, 2078–2087 (2026). 10.1038/s41556-026-02059-8

## REFERENCES

1 Laqtom, N. N. et al. CLN3 is required for the clearance of glycerophosphodiesters from lysosomes. Nature 609, 1005–1011 (2022). 10.1038/s41586-022-05221-y

2 Fahy, E., Sud, M., Cotter, D. & Subramaniam, S. LIPID MAPS online tools for lipid research. Nucleic Acids Research 35, W606–W612 (2007). 10.1093/nar/gkm324

3 Tsugawa, H. et al. MS-DIAL: data-independent MS/MS deconvolution for comprehensive metabolome analysis. Nature Methods 12, 523–526 (2015). 10.1038/nmeth.3393

4 Tsugawa, H. et al. A lipidome atlas in MS-DIAL 4. Nature Biotechnology 38, 1159–1163 (2020). 10.1038/s41587-020-0531-2

5 Hughes, C. S., Moggridge, S., Müller, T., Sorensen, P. H., Morin, G. B. & Krijgsveld, J. Single-pot, solid-phase-enhanced sample preparation for proteomics experiments. Nature Protocols 14, 68–85 (2019). 10.1038/s41596-018-0082-x

6 Meier, F. et al. diaPASEF: parallel accumulation–serial fragmentation combined with data-independent acquisition. Nature Methods 17, 1229–1236 (2020). 10.1038/s41592-020-00998-0

7 Abramson, J. et al. Accurate structure prediction of biomolecular interactions with AlphaFold 3. Nature 630, 493–500 (2024). 10.1038/s41586-024-07487-w

8 Meng, E. C. et al. UCSF ChimeraX: Tools for structure building and analysis. Protein Sci 32, e4792 (2023). 10.1002/pro.4792

9 Madeira, F. et al. The EMBL-EBI Job Dispatcher sequence analysis tools framework in 2024. Nucleic Acids Res 52, W521–w525 (2024). 10.1093/nar/gkae241

10 Robert, X. & Gouet, P. Deciphering key features in protein structures with the new ENDscript server. Nucleic Acids Res 42, W320–324 (2014). 10.1093/nar/gku316

11 Schindelin, J. et al. Fiji: an open-source platform for biological-image analysis. Nature Methods 9, 676–682 (2012). 10.1038/nmeth.2019

12 Conant, D. et al. Inference of CRISPR Edits from Sanger Trace Data. The CRISPR Journal 5, 123–130 (2022). 10.1089/crispr.2021.0113

